# The surface receptor CD69 facilitates enduring CD4^+^ T cell skin accumulation

**DOI:** 10.64898/2026.12.12.773365

**Authors:** Rio E Barrere-Cain, Andrea M DeRogatis, Chloe Zhang, Cierra Rose Ahlstrand, Antonin Weckel, Hitoshi Terui, Eric Dean Merrill, K Mark Ansel, Tiffany C Scharschmidt

## Abstract

CD4^+^ T cells play a critical role in supporting skin homeostatic functions. In diseases such as atopic dermatitis and psoriasis, these same cells drive chronic skin inflammation. These beneficial as well as pathologic functions require CD4^+^ T cells to enter and then persist in the skin. However, compared with CD8^+^ T cells, the mechanisms underlying the accumulation and retention of CD4^+^ T cells in the skin remain understudied, particularly under conditions of relative homeostasis. Here, we developed an OT-II adoptive transfer model capable of generating a population of antigen-specific CD4^+^ T cells in the skin that remain detectable for 6 months after the last antigen exposure and re-expand upon antigen rechallenge. CD69 is a surface receptor widely used as a marker of skin tissue residence, but whose functional role in regulating CD4^+^ T cells in the skin has never been directly interrogated. We paired our adoptive transfer model with both genetic depletion and overexpression of CD69 to show that it facilitates the enduring accumulation of CD4^+^ T cells in the skin. Examining our model in a rechallenge context, we demonstrated that skin-localized CD4^+^ T cells contribute to the inflammatory response following repeat topical antigen exposure and CD69 expression further enhances the resulting tissue pathology.

## Introduction

CD4^+^ T cells play a critical role in supporting skin homeostatic functions, including wound healing^1^, sensory axon growth,^2^ hair follicle protection,^3^ and pathogen defense.^4–7^ In the context of diseases such as atopic dermatitis or psoriasis, these same cells are drivers of chronic skin inflammation.^5,8–10^ These beneficial as well as pathologic functions require CD4^+^ T cells to enter and persist in skin. However, compared with CD8^+^ T cells, the mechanisms underlying the accumulation and retention of CD4^+^ T cells in the skin remain understudied, particularly in conditions of relative tissue homeostasis.

Coordinated regulation of T cell behavior via cytokines, surface receptors, transcriptional states, and metabolic programs prevents tissue egress and promotes cell survival in the skin.^11,12^ This is best defined for CD8^+^ T cells, where reduced expression of the transcription factor Klf2 and its target, the sphingosine-1-phosphate receptor 1 (S1PR1),^13^ limits tissue egress, while sensing of TGF*β*, IL-7, and IL-15 promotes establishment and maintenance of a skin-resident population.^14–16^ Additional transcriptional and metabolic programs can also support CD8^+^ T cell skin retention and survival.^13–15,17–21^ For CD4^+^ T cells, several cytokines and chemokines have been shown to instruct their behavior in skin. IL-7 from keratinocytes promotes maintenance of CD4^+^ T cells around hair follicles.^22^ IL-23 from CD301b^+^ myeloid cells is required for their proliferation and survival in skin, as well as their response to *C. albicans* infection and imiquimod-induced dermatitis.^5^ CXCL16 from type 2 conventional dendritic cells supports survival, proliferation and cytokine production of skin CXCR6^+^ CD4^+^ T cells in multiple murine dermatitis models.^9^ Most early work on skin resident memory T cells employed viral infection models such as vaccinia virus and herpes simplex virus, which primarily induce CD8^+^ rather than CD4^+^ immune responses.^12^ This CD8^+^ bias among preferred model systems, along with the fact that skin CD4^+^ T cells localize deeper in skin and display more regular trafficking to skin-draining lymph nodes (SDLN) compared to their predominantly epidermal CD8^+^ counterparts, has resulted in comparatively fewer studies examining residency of CD4^+^ T cells in skin.^19,23,24^ The relative lack of research on CD4^+^ skin T cells is notable given their abundance in healthy human skin and their contributions to chronic inflammatory skin disease.^8,25^

One of the most widely used markers to identify tissue-resident T cells is the surface receptor CD69, which can bind to S1PR1 and cause its internalization.^25–28^ S1P is concentrated in plasma; thus sensing of the S1P gradient pulls cells out of tissue and into circulation.^29–32^ Studies using CD69 knockouts have shown that this receptor is necessary for CD8^+^ skin-resident memory T cell formation^19^ and retention,^33^ likely due to its antagonism of S1PR1. However, whether CD69 is required for skin CD4^+^ T cell accumulation and retention has not been directly examined, nor whether CD69 levels in CD69-expressing cells can further modulate these capacities.

Here, we developed an OT-II adoptive transfer model capable of generating a population of antigen-specific CD4^+^ T cells in the skin, which remains detectable for 6 months after the last antigen exposure, re-expands upon antigen rechallenge, and expresses progressively higher levels of the surface receptors CD69 and CD103. Distinct from most previous studies, this model uses topical application of OVA peptide following light tape-stripping, avoiding high degrees of tissue inflammation or models of infection. Moreover, it can be leveraged in an immune-competent host. Establishment of this enduring CD4^+^ population in the skin allowed us to study its longitudinal behavior and the role of CD69 in its tissue recruitment and persistence. To that end, we leveraged a transgenic mouse model that achieves CD69 overexpression from its endogenous locus due to slowed mRNA degradation. Through a series of combined and parallel adoptive transfer studies, we show that CD69 expression by CD4^+^ T cells facilitates their skin accumulation, leading to increased tissue pathology in a model of antigen-rechallenge. Thus, we identify CD69 as a key mediator of skin memory CD4^+^ T cell accumulation even under conditions of relative tissue homeostasis, definitively extending a paradigm for skin-resident T cells to the CD4^+^ population.

## Results

### Repeated topical antigen exposure generates a skin-localized CD4^+^ T cell population

To interrogate the underlying mechanisms that contribute to CD4^+^ T cell localization and retention in skin, we developed a novel model enabling study of antigen-specific CD4^+^ T cell dynamics in the context of minimal skin inflammation. Repeated topical application of OVA peptide following initial mild skin abrasion paired with adoptive transfer of OVA-specific OT-II cells led to generation of a skin-localized population of donor OT-II cells. After a week-long priming period with topical OVA peptide, OT-II donor cells were detectable both in skin-draining lymph nodes (SDLN) and back skin (**Fig. 1A**; **1B**). In OVA-treated mice skin, OT-II donor cells constituted 1 - 5% of CD4^+^ T cells in back skin, whereas a significantly smaller percentage was seen in mice treated with the vehicle control, DMSO; similar trends were observed in total skin OT-II cell counts (**Fig. 1C**; **1B; S1B**). During the priming window, a robust population of OT-II cells was also detectable in the SDLN, forming a potential reservoir of OT-II cells available to traffic to the skin.

**Figure 1:**
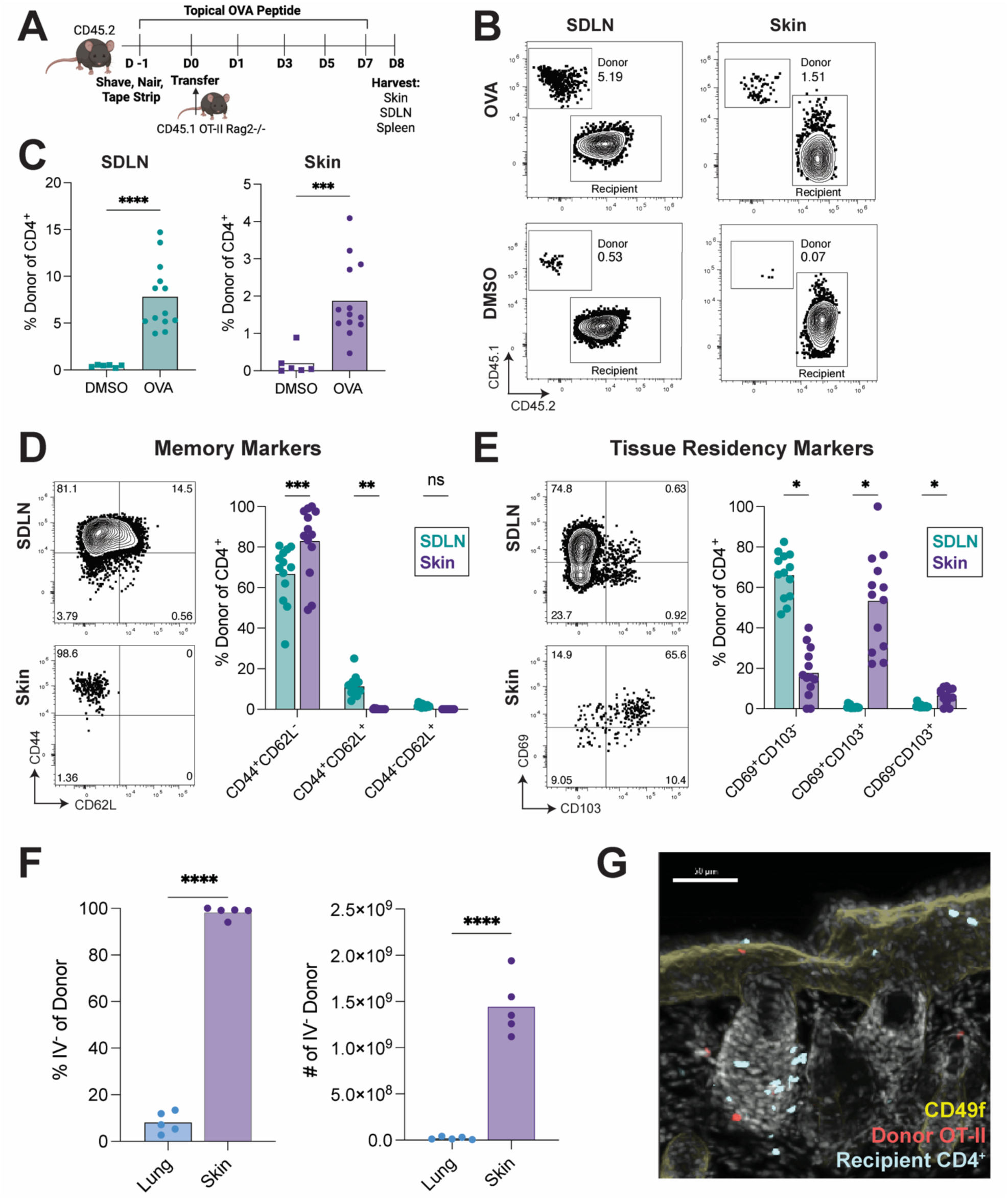
Topical antigen exposure generates a skin-localized CD4^+^ T cell population with a residency signature. (A) Schema for model that pairs topical OVA application with adoptive transfer of antigen-specific (OT-II) CD4^+^ T cells. (B) Representative flow plots of donor and recipient cell populations in the SDLN and skin at day 8; (C) Percentage of OT-II donor cells in the SDLN or Skin at day 8; (D) Representative flow plots and mean expression of CD44 and CD62L by donor cells from the SDLN and skin at day 8; (E) Representative flow plots and mean expression of CD69 and CD103 by donors cells from the SDLN and skin at day 8; (F) Mean percentage and number of intravenous labelling negative donor cells in the lung and skin at day 8; (G) Representative confocal image of back skin hair follicle at 20x showing donor cells and endogenous CD4^+^ T cells on day 8. Data are pooled from two to three independent experiments. Bars indicate mean. Statistical significance was assessed using the Mann–Whitney test for comparisons between two groups and two-way ANOVA with Bonferroni’s multiple-comparisons test when multiple comparisons were performed. *p < 0.05, **p < 0.01, ***p < 0.001; ns, not significant.

To characterize the antigen-specific CD4^+^ T cell population generated via repeated topical OVA exposure, we used a spectral flow cytometry panel which included lineage, activation and tissue residency markers. Skin-localized OT-II cells were mainly effector memory cells (CD44^Hi^CD62L^Lo^) while the SDLN contained a more varied OT-II cell population consisting mostly of effector and central memory (CD44^Hi^CD62L^Hi^) cells (**Fig. 1D**). Additionally, most OT-II donor cells were Foxp3^neg^, with lower percentages of OT-II Foxp3^+^ regulatory T cells in both the SDLN and skin as compared to the endogenous CD4^+^ T cell population (**Fig. S1C**). Although tissue-resident populations can be defined by a range of surface markers and transcription factors^34^, we used the canonical markers CD69 and CD103^15^ to evaluate the residency phenotype of donor OT-II cells. A day after the last antigen exposure, the majority of OT-II cells in skin expressed CD69, CD103 or both (**Fig. 1E**), reflecting proportions seen in the endogenous skin CD4^+^ T cell population (**Fig. S1D-E**). Most OT-II cells in the SDLN expressed CD69, likely reflecting strong T-cell receptor signaling following OVA presentation, with only a minority co-expressing CD69 and CD103.

### Topical antigen exposure preferentially localizes OT-II cells to the dermis

To investigate whether the skin OT-II cells detected by flow cytometry were localized to the tissue parenchyma or dermal blood vessels, we performed intravenous (IV) labelling with an additional CD45 antibody before harvesting the back skin and skin draining lymph nodes. We also harvested lungs and lung-draining lymph nodes as a cross-tissue comparison. Compared to lung, back skin contained both a significantly larger proportion of IV^−^ OT-II cells and a greater number of IV^−^ OT-II cells, indicating that most skin OT-II cells were indeed residing in the tissue parenchyma (**Fig. 1F**). Most OT-II cells from the lung were IV^+^ circulating cells (**Fig. S1F**), supporting that topical OVA peptide exposure in our model generates a skin-enriched antigen-specific population. Both skin draining and lung draining lymph nodes also contained IV^−^ OT-II cells (Fig. S1G-H).

Having established their residency in the skin parenchyma, we next evaluated the niche localization of our OTII population. In healthy skin, endogenous CD4^+^ T cells are distributed within the dermis, with both conventional and regulatory T cells clustering around hair follicles.^22,35^ To determine the skin location of our donor OT-II cells, we adoptively transferred GFP^+^ OT-II cells into recipient mice that would enable inducible labelling of endogenous skin CD4^+^ T cells, i.e. *Cd4^creERT2^* mice crossed to the Ai14 reporter and treated topically with the active metabolite of tamoxifen, 4’ hydroxytamoxifen (4’OHT).^3^ Confocal imaging of back skin on day 8 revealed that GFP^+^ donor cells, rather than exhibiting a unique localization pattern, behaved similarly to endogenous tdTomato-labelled CD4^+^ T cells, specifically accumulating in the dermis with notable populations in the bulge region of the hair follicle (**Fig. 1G; Fig. S1I**). These findings indicate that OT-II cells in our model are distributed throughout the dermis in a similar pattern to endogenous CD4^+^ T cells.

### A population of skin-localized OT-II cells is retained long-term and re-expands in the skin

Given that skin-resident CD8^+^ T cells are maintained in the skin long term^45,4436^ while CD4^+^ T cells exhibit more dynamic tissue trafficking^28,23^ we wanted to determine how long our donor OT-II population was detectable in the skin. One day after the last antigen exposure during initial priming, OT-II cells accumulate in both the back skin and the SDLN. However, within a month, there is a significant 10-fold contraction of the SDLN OT-II donor population (**Fig. 2A**; **2B**). In contrast, the proportion of OT-II cells in the skin stays relatively stable after a month. The skin OT-II population begins to decrease by 3 months, with a small but persistent population detectable even 6 months after last antigen exposure, suggesting that a durable population is maintained in the skin long-term (**Fig. S2A**).

**Figure 2:**
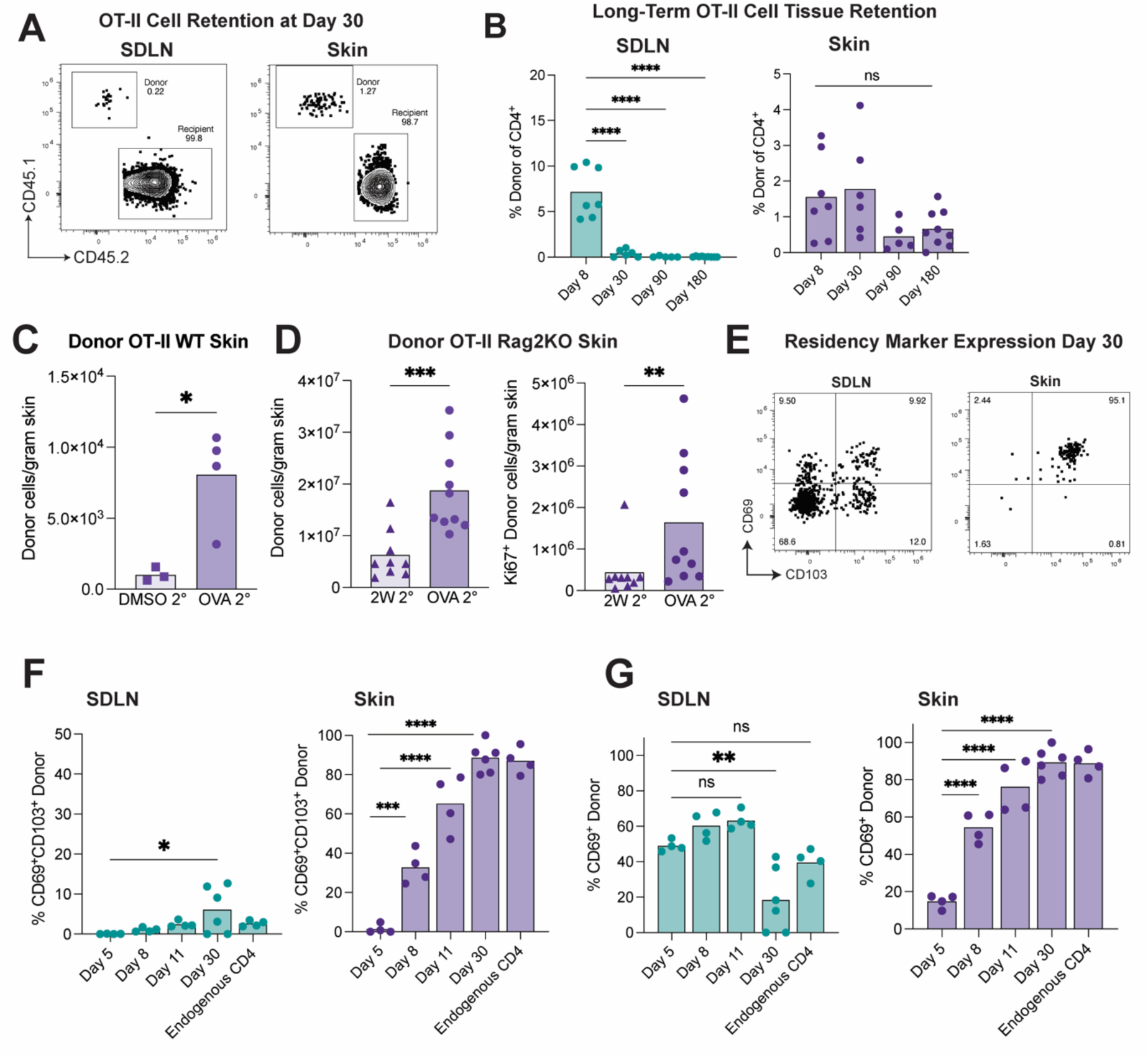
Skin-localized donor cells are durable and can re-expand in situ. (A) Representative flow plots of OT-II donor cells from the SDLN and skin 30 days since last antigen exposure; (B) Mean percentage of OT-II donor cells from the SDLN and skin up to 6 months after the last antigen exposure; (C) Mean number of OT-II in the skin of WT mice treated with intraperitoneal FTY720 during an OVA or DMSO vehicle control rechallenge; (D) Mean number of total and Ki67^+^ OT-II donor cells per gram of skin following topical OVA peptide or control 2W peptide rechallenge of Rag2KO recipients treated with FTY720; (E) Representative flow plots of CD69 and CD103 expression by OT-II donor cells in the SDLN and skin at day 30; (F) Mean percentage of OT-II donor cells co-expressing CD69 and CD103 in the SDLN and skin during priming and one month after the last antigen exposure. Recipient CD4^+^ T cells are included for comparison; (G) Mean percentage of OT-II donor cells expressing CD69 in the SDLN and skin during priming and one month after the last antigen exposure with recipient CD4^+^ T cells for comparison. Data in 2B, 2D are pooled from three independent experiments and data in 2F-G are pooled from two independent experiments. Bars indicate mean. Statistical significance was assessed using the Mann–Whitney test for comparisons between two groups and two-way ANOVA with Bonferroni’s multiple-comparisons test when multiple comparisons were performed. *p < 0.05, **p < 0.01, ***p < 0.001, ****p < 0.0001; ns, not significant.

To determine how closely the skin-localized OT-II cells generated in our model resemble functional CD4^+^ T_RM_, we assessed their memory capacity. We treated mice with topical OVA peptide to generate a primary response, waited 1.5 - 2 weeks and then applied either a control or a second round of OVA peptide. There was a significant increase in both the number and percent of OT-II cells in the back skin of mice rechallenged with OVA compared to those treated with the DMSO vehicle control (**Fig. 2C; S2B-C**). This expansion occurred in the presence of FTY720, a drug that limits lymphocyte trafficking by inducing the internalization of S1PR1,^37,38^ indicating that most of it was due to in situ proliferation. In WT mice, our model yields a population of OT-II cells that accounts for ∼1–5% of total skin CD4^+^ T cells. To generate a more robust skin population of antigen-specific cells to enable additional mechanistic interrogation of CD4^+^ T cell accumulation and retention, we performed experiments using Rag2 knockout (*Rag2^−/-^*) recipients in parallel with our WT recipient experiments. *Rag2^−/-^* mice lack mature T cells, allowing the entire skin T cell niche to be filled by adoptively transferred donor OT-II cells. Similar to what we observed in WT recipients, topical OVA rechallenge in the presence of FTY720 led to a significant expansion of OT-II cells in the skin of *Rag2^−/-^* mice (**Fig. 2D**). A greater number of Ki67^+^ OT-II cells were also present in the skin following rechallenge, supporting their in vivo proliferative capacity. Taken together, these data highlight the generation of a skin-localized CD4^+^ T memory cell population following repeated topical antigen exposure, even in minimally inflamed skin.

### CD69 expression is temporally associated with CD4^+^ T cell skin accumulation

We next examined markers of tissue residency during initial skin accumulation to characterize the kinetics of skin OT-II cells adopting a tissue-resident signature. We assessed co-expression of CD69 and CD103 at early time points during the primary response and at a month after adoptive transfer. On day five, very few CD69^+^CD103^+^ OT-II cells were detectable in back skin. Subsequently, there was a steady increase in the proportion of these double-positive cells, with almost all skin OT-II cells expressing both CD69 and CD103 by one month (**Fig. 2E-F; S2D; S2F-G**). This trend was reflected in CD69 expression separately, with both the number and percentage of CD69-expressing skin OT-II donor cells increasing with time (**Fig. 2G; S2E**). At one month, ∼80–100% of cells were double-positive, closely mirroring the CD69 and CD103 expression observed in endogenous skin CD4^+^ T cells from recipient mice. In contrast, the proportion of SDLN OT-II cells expressing both CD69 and CD103 started and remained low. Interestingly, the highest proportion of SDLN CD69^+^CD103^+^ cells was observed at one month, possibly reflecting increased trafficking between the SDLN and the back skin, although this trend was not reflected in cell counts (**Fig. S2D**).

### CD69 expression by CD4^+^ T cells facilitates their persistent accumulation in skin

Two pieces of data from our adoptive transfer model implicate CD69 in CD4^+^ T cell skin accumulation: CD69 expression increases in the skin donor cell population with time post-adoptive transfer and CD69 expression is significantly higher in skin donor cells compared to SDLN donor cells (**Fig. 2G**). To functionally test the role of CD69 in regulating skin CD4^+^ T cell accumulation, we used a mouse model that overexpresses CD69 from the endogenous genetic locus, henceforth referred to as CD69++ (unpublished). CD69++ mice are missing the beta portion of the *Cd69* gene’s 3’ untranslated region, causing decreased *Cd69* mRNA degradation and increased transcript half-life. As a result, when *Cd69* is transcribed, CD69++ mice have modestly elevated expression of endogenous CD69 protein (unpublished). Despite this, adult CD69++ mice have similar CD4^+^ densities in the skin, SDLN, and blood compared to wild-type (WT) mice, with a slightly increased density in the spleen (**Fig. S3A**).

To adopt CD69++ mice for use in our model, we crossed them with OT-II mice then performed co-transfers of CD69++ OT-II (CD45.2) and WT OT-II (CD45.1) cells into congenically-marked (CD45.1/2) WT recipients (**Fig. 3A**). Because donor cells were not pre-activated, both CD69++ and WT OT-II cells expressed similarly low levels of CD69 and other key CD4^+^ markers including CD25, CD44, CD103, FOXP3, Ki67, and CD62L at the time of transfer (**Fig. S3B**). After transfer, topical OVA peptide application led to donor cell activation, and, at day 8 post-transfer, CD69++ cells had higher CD69 expression in both the SDLN and skin than WT OT-II cells (**Fig. S3C, S3D**). CD69++ cells also outcompeted WT donor cells in their capacity for skin accumulation by about 1.7-fold. In comparison, they demonstrated a more subtle but statistically significant advantage in the spleen and no difference in the SDLN (**Fig. 3B, 3C, 3D**). In parallel experiments harvested two weeks after the last OVA peptide treatment, CD69++ donor cells retained their advantage over WT in the skin, with no effects by genotype seen in the spleen or SDLN (**Fig. 3E, 3F, 3G**). Of note, control experiments in which WT CD45.2 and WT CD45.1 OT-II donor cells were co-transferred showed no effects attributable to the congenic marker alone (**Fig. S3E**). Additionally, the lack of differences in retention between CD69++ and WT OT-II in the spleen and SDLN on day 24 indicates that CD69 overexpression does not simply confer a tissue-agnostic proliferative advantage.

**Figure 3:**
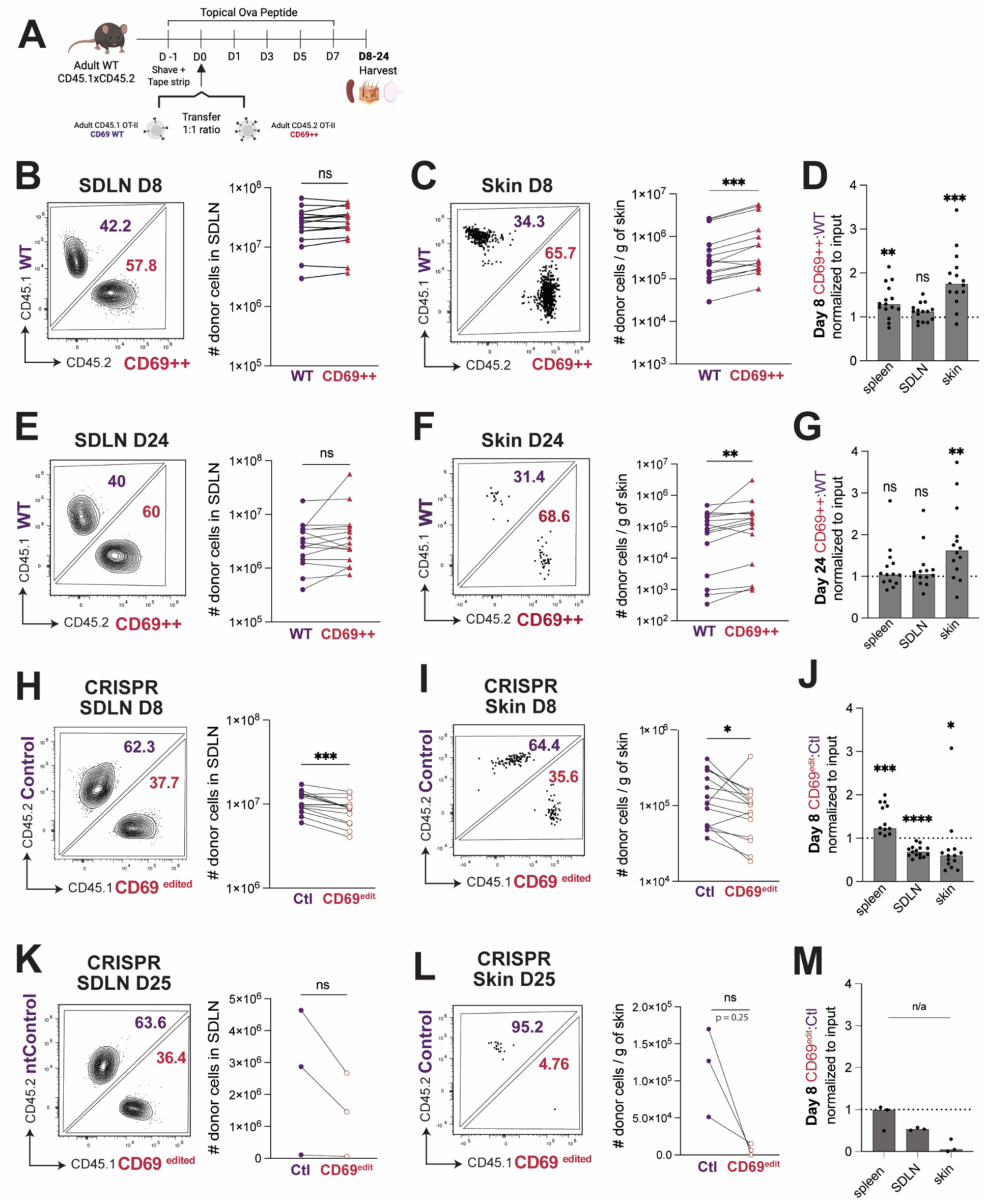
CD69 facilitates sustained CD4^+^ T cell accumulation in the skin. (A) WT and CD69 overexpressing (CD69++) OT-II cells were co-transferred into WT recipient mice and harvested at day 8 and day 24; (B) Representative flow plots and paired quantification of WT and CD69++ donor cells in recipient SDLN at day 8 post-transfer; (C) Flow plots and paired quantification of WT and CD69++ donor cells in recipient skin at day 8; (D) Ratio of CD69++ to WT donor cells at day 8 in the spleen, SDLN, and skin, normalized to the cell ratio at transfer (E) Representative flow plots and paired quantification of WT and CD69++ donor cells in recipient SDLN at day 24 post-transfer; (F) Representative flow plots and paired quantification of WT and CD69++ donor cells in recipient skin at day 24; (G) Ratio of CD69++ to WT donor cells at day 24 for the spleen, SDLN, and skin, normalized to the cell ratio at transfer; (H) Representative flow plots and paired quantification of non-targeting control and CD69 CRISPR edited donor cells in recipient SDLN at day 8; (I) Flow plots and paired quantification of non-targeting control and CD69 CRISPR edited cells in recipient skin at day 8; (J) Ratio of CD69 CRISPR edited to control donor cells at day 8 for the spleen, SDLN, and skin, normalized to the ratio at input (K) Representative Flow plots and paired quantification of non-targeting control and CD69 CRISPR edited cells in recipient SDLN at day 24 post-transfer; (L) Representative flow plots and paired quantification of non-targeting control and CD69 CRISPR edited cells in recipient skin at day 24; (M) Ratio of CD69 edited to control donor cells at day 24 for the spleen, SDLN, and skin, normalized to the cell ratio at transfer. B-D are compiled from 4 independent experiments, E-G are compiled from 5 independent experiments, H-J are compiled from 3 independent experiments. Bars indicate median. Wilcoxon matched-pairs signed rank test used for paired donor cell analyses. For ratios, Wilcoxon signed rank test was used to compare to a theoretical median of 1. * p < 0.05, ** p < 0.01 ***, p < 0.001, ns = not significant.

We next used CRISPR editing to investigate whether CD69 is necessary for the accumulation of skin CD4^+^ T cells, delivering Cas9 protein, tracrRNA, and targeting crRNA guides to activated OT-II prior to their transfer. A CD69-targeting guide and nontargeting guide were delivered to CD45.1 and CD45.2 OT-II cells to distinguish control and CD69-edited donor cells post-transfer, with the congenic marker for each group alternating across experiments to exclude that as a confounding factor. TIDE analysis,^39^ which quantifies CRISPR-induced indels in sanger sequencing, as well as CD69 staining after *α*CD3/*α*CD28 stimulation, confirmed roughly 75% editing efficiency in cells pre-transfer (**Fig. S3F, S3G**). Post-stimulation Ki67 expression was similar between genotypes, suggesting that CD69 editing did not hinder cell proliferative capacity (**Fig. S3H**). On day 8 following co-transfer, CD69-edited OT-II cells were significantly outnumbered by their control counterparts in the SDLN and skin but showed a relative accumulation advantage in the spleen (**Fig. 3H, 3I, 3J**). A similar pattern also persisted two weeks after the last OVA peptide exposure (**Fig. 3K, 3L, 3M**). Of note, even with imperfect editing efficiency, the percent of CD69 positive cells remained significantly lower in the CD69-edited versus control population both SDLN and skin at day 8 post-transfer (**Fig. 3I**). This finding that CRISPR disruption of CD69 leads to reduced CD4^+^ T cell accumulation in skin and SDLN is consistent with previous data from CD69^−/-^ mice showing that the absence of CD69 facilitates T cell egress out of lymph nodes^40^ and decreases CD8^+^ retention in skin following intradermal transfer.^33^ In contrast, the apparent accumulation advantage of CD69-edited OT-II over control OT-II in the well vascularized spleen may indicate a heightened frequency of CD69-edited cells in circulation. Taken together, these adoptive transfer experiments suggest that CD69 facilitates and is necessary for CD4^+^ T cell accumulation in the skin.

### CD69 may contribute to CD4^+^ T cell skin accumulation via subtle effects on trafficking

We next sought to understand the mechanistic basis by which CD69 facilitates CD4^+^ T cell skin accumulation, testing three non-mutually exclusive possibilities: augmented proliferation, decreased apoptosis, and increased dwell time. To assess the impact of CD69 on CD4^+^ T cell proliferation, we performed co-transfers of WT and CD69++ OT-II donor cells stained with cell trace violet (CTV) and quantified CTV dilution in the SDLN three days post-transfer. We chose this time point because it allowed sufficient time for cells to encounter cognate antigen and enter a proliferative state without undergoing too many cell divisions to reliably detect CTV. We observed that CD69++ and WT donor cells had similar rates of dye dilution in the SDLN at day 3 post-transfer (**Fig. 4A**, **4B**). This lack of a proliferative advantage for CD69++ donor cells suggests that their advantage in skin does not stem from increased proliferation after activation in the SDLN. Consistent with this, CD69++ and WT donor cells also had similar levels of Ki67 in the SDLN and the skin at day 8 post-transfer (**Fig. S4A**). Next, to compare rates of apoptosis between CD69++ and WT CD4^+^ T cells, we stained with annexin V, which binds phosphatidylserine, a phospholipid that translocates to the outer cell membrane during apoptosis. We cultured single-cell suspensions of SDLN from CD69++ or WT OT-II mice for 4 days with OVA peptide, allowing antigen presentation by endogenous cells. Compared to staurosporine-treated cells, which showed high annexin V binding, SDLN cells had detectable but comparatively modest levels, with no differences were seen between genotypes (**Fig. 4C**, **4D**). While not fully excluding the potential for differential proliferation or apoptosis of CD69++ CD4^+^ T cells after they arrive in the skin, these results led us to explore the alternative explanation that CD69 expression primarily affects CD4^+^ T cell skin accumulation based on increased dwell time of cells in the tissue.

**Figure 4:**
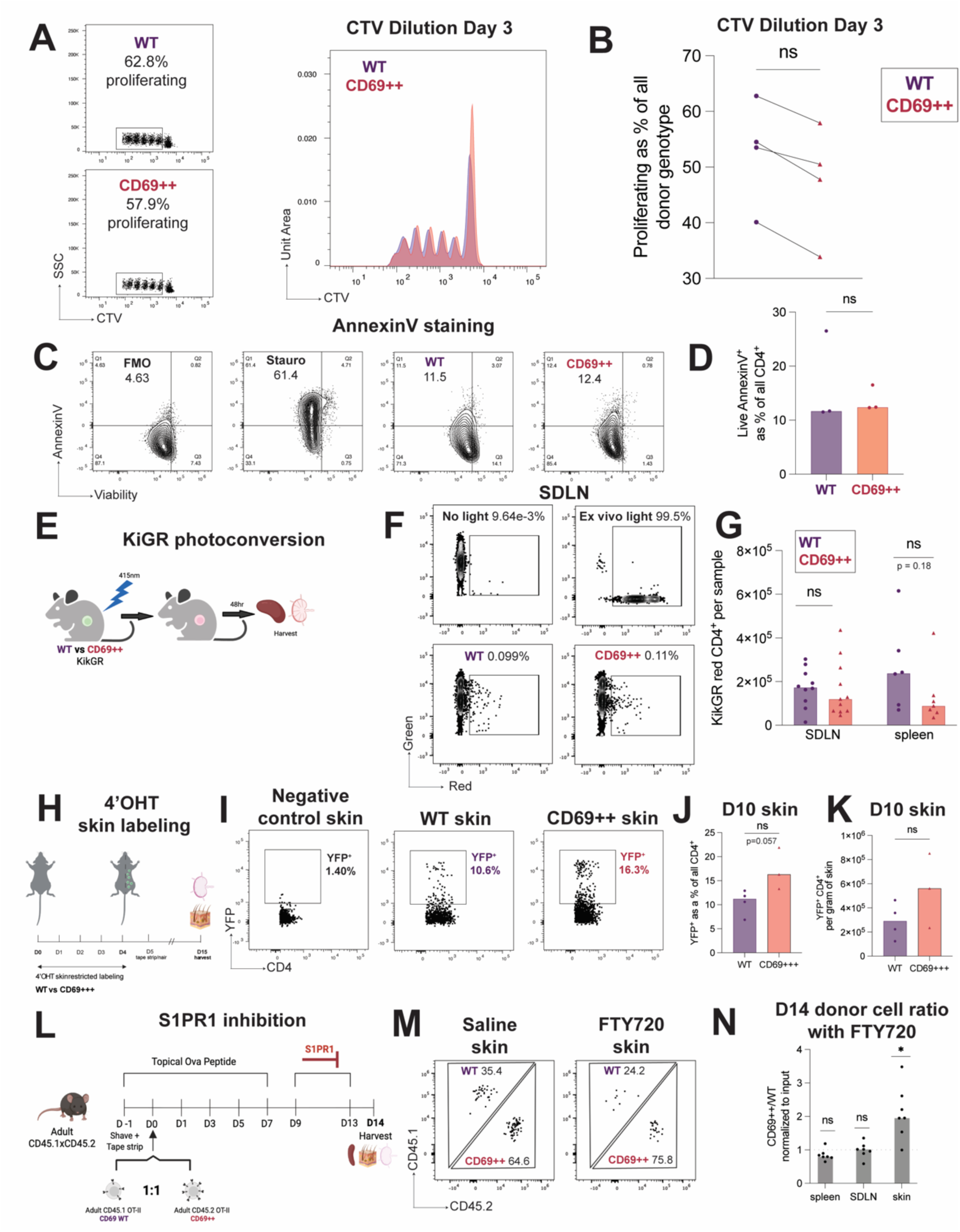
CD69 may contribute to CD4^+^ T cell skin accumulation via subtle effects on trafficking. (A) Histogram of cell trace violet (CTV) dilution in WT and CD69 overexpressing (CD69++) donor cells in recipient SDLN at day 3 post-adoptive transfer; (B) Cell trace violet quantification from A; (C) Representative flow plots of Annexin V staining in WT and CD69++ donor cells from SDLN single cell suspension after four days of ex-vivo culture with ovalbumin peptide, 5uM staurosporine is the positive control; (D) Quantification of Annexin V positive viability dye negative cells from C; (E) The spleen and SDLN of Kikume green-red (KikGR) mice were harvested 48 hours post skin-directed photoconversion; (F) Representative flow plots of SDLN green (FITC) and red (PE) fluorescence in CD4^+^ T cells 48hr post-photoconversion; (G) Quantification of red Kikume cells 48 hours post-photoconversion in the SDLN and spleen of WT and CD69 overexpression (CD69++) mice; (H) Schema for skin-restricted labeling using topical 4’hydroxytamoxifen applied to skin of WT and CD69++ Ubiquitin^CreERT2^ Rosa26YFP mice; (I) Representative flow plots of YFP^+^ CD4^+^ cells in WT and CD69++ mice; (J) YFP^+^ cells as a percent of all CD4^+^ cells in the skin of WT and CD69++ mice; (K) Absolute number quantification of YFP^+^ CD4^+^ cells in the skin of WT and CD69++ mice; (L) WT and CD69++ OT-II cells were co-transferred into WT recipient mice with recipients receiving topical FTY720, a functional S1PR1 antagonist, between days 9 and 13 post-transfer; (M) Representative flow plots of skin WT and CD69++ donor cells at day 14 from recipients treated with saline control or FTY720; (N) Ratio of CD69++ to WT donor cells at day 14 for the spleen, SDLN, and skin of FTY720 treated mice, normalized to the donor cell ratio at input. G is compiled from 3 independent experiments. N is compiled from 2 independent experiments. Bars indicate median. Mann-Whitney test used for unpaired analyses. Wilcoxon matched-pairs signed rank test used for paired donor cell analyses. Wilcoxon signed rank test used to compare ratios to a theoretical median of 1. * p < 0.05, ** p < 0.01 ***, p < 0.001, ns = not significant.

As a first strategy to measure the relative egress of CD69++ versus WT CD4^+^ T cells from the skin, we used KikGR mice, in which an endogenously expressed green fluorescent protein changes conformation and fluoresces red when exposed to light at 415 nm wavelength.^41^ Cells in skin at the time of photoconversion are labeled red, while cells in deeper tissues, such as SDLN, remain green. We photoconverted shaved back skin of WT or CD69++ KikGR mice, then measured rates of red cell CD4^+^ accumulation in the SDLN and spleen 48 hours later, a time point when egressed red CD4^+^ cells became detectable and before significant fluorescent protein turnover (**Fig. 4E**, **4F**).^23^ The small but detectable population of red CD4^+^ cell in SDLN at this time point did not differ between WT and CD69++ mice, suggesting no differences in the rate of CD4^+^ skin egress within a 48-hour timeframe (**Fig. 4G**). A non-significant trend towards decreased red CD4^+^ cell accumulation in the spleens of CD69++ mice compared to WT suggested that CD69 overexpression might modestly slow CD4^+^ T cell trafficking from skin to systemic circulation.

We reasoned that a 48hr timeframe might be too short to see differences between WT and CD69++ donor cell trafficking out of the skin. We thus developed a model to enable more durable, skin-specific cell labeling. We bred CD69 3’UTRko mice to Ubiquitin^CreERT2^Rosa26^YFP^ mice, in which the CreERT2 fusion protein translocates to the nucleus and induces yellow fluorescent protein (YFP) expression only upon tamoxifen exposure. Here, to maximize our chances of seeing subtle CD69-dependent trafficking differences, we used CD69 3’UTRko mice (CD69+++). CD69+++ mice lack the entire Cd69 3’UTR, leading to an even longer mRNA half-life and higher CD69 protein expression than in CD69++ mice, which only lack a portion of the Cd69 3’UTR. To enable skin-specific labeling, we took advantage of the above-described approach of topical 4’OHT application directly to shaved back skin. After 5 days of labelling, we waited an additional 11 days before assessing the number of labeled cells in the back skin of WT versus CD69+++ mice (**Fig. 4H**). We observed a trending but not significant increase in the percentage and number of labeled CD4^+^ cells retained in the skin of CD69+++ versus WT mice, suggesting that CD69 may have a modest effect on increasing CD4^+^ dwell time in the skin (**Fig. 4I, 4J, 4K**).

### CD69 can facilitate CD4^+^ T cell skin maintenance in the presence of S1PR1 inhibition

CD69’s antagonistic relationship with the sphingosine 1-phosphate receptor 1 (S1PR1) is one mechanism by which CD69 has been shown to modulate CD4^+^ and CD8^+^ T cell dwell time in lymphoid organs as well as skin retention of CD8^+^ T cells.^27,28,33,40^ CD69 binding to S1PR1 leads to the latter’s internalization, preventing lymphocytes from sensing the sphingosine 1-phosphate gradient that is designed to pull them into circulation.^27,40^ In CD69++ mice, polyclonal SDLN CD4^+^ cells showed a trend toward lower S1PR1 expression compared to WT, consistent with this model of antagonism (**Fig. S4B, S4C**). To test whether the augmented skin accumulation we observed in CD69++ versus WT CD4^+^ OT-II cells was mediated by S1PR1, we used FTY720, a functional antagonist of S1PR1.^37,38^ Following co-transfer and establishment of CD69++ and WT donor cells in the skin by day 8, we started delivering alternating doses of topical and intraperitoneal FTY720 between days 9 and 13 (**Fig. 4L**). On day 14, we observed significantly fewer CD4^+^ cells in the blood of FTY720-treated mice than in vehicle control mice, indicating that FTY720 efficiently internalizes S1PR1 (**Fig. S4D**). However, CD69++ donor cells maintained their clear advantage over WT donor cells in the skin despite FTY720 treatment (**Fig. 4M, 4N, Fig. S4E**). Thus, once CD69++ T cells have reached the skin, they do not rely on ongoing S1PR1 sensing to maintain a retention advantage over WT cells, at least over a 6-day window.

### Skin-localized CD4^+^ T cells contribute to the inflammatory response following topical antigen rechallenge

Having established a model for tracking antigen-specific memory CD4^+^ T cells in the skin, we sought to further dissect their contribution to tissue pathology associated with repeated topical antigen exposure. To this end, we performed an OVA peptide rechallenge where all mice received an OVA peptide primary exposure followed two weeks later by application of either more OVA peptide or an inert peptide they had not experienced before, 2W (**Fig. 5A**). For this rechallenge response, we used *Rag2^−/-^* recipient mice because their empty skin niche allowed for a more robust population of OT-II donor cells in the skin with which to study re-expansion. Throughout the secondary antigen exposure, all mice received FTY720 treatment to block lymphocyte trafficking from the SDLN to skin, allowing us to detect changes in the skin due primarily to in situ proliferation and cytokine production. Compared to 2W-challenged mice, those re-exposed to OVA peptide demonstrated ear thickening, increased donor cell proliferation, denser immune cell infiltration as seen by ear skin histology, and higher levels of inflammatory cytokines as measured by ELISA (**Fig. 5B-F, Fig. S5A**). Inflammatory cytokines elevated in OVA-treated skin included those driven by the innate immune system, such as IL-1*β* and TNF*α*, but also those secreted primarily by lymphocytes such as IL-4 and IL-17 (**Fig. 5F, Fig. S5A**). This is consistent with bidirectional interactions between antigen-specific T cells and innate immune cells as key drivers of inflammation upon rechallenge. No difference in IL-2 levels and a trend toward elevation in IL-10 in OVA peptide-treated skin suggest only a mild tolerogenic response upon OT-II cell reactivation, consistent with the fact that we saw a relatively low percentage of regulatory T cells among this population (**Figure S1C**). Together, these complementary measures of inflammation support a role for skin-localized CD4^+^ T cells in the inflammatory response to repeated topical antigen exposure.

**Figure 5:**
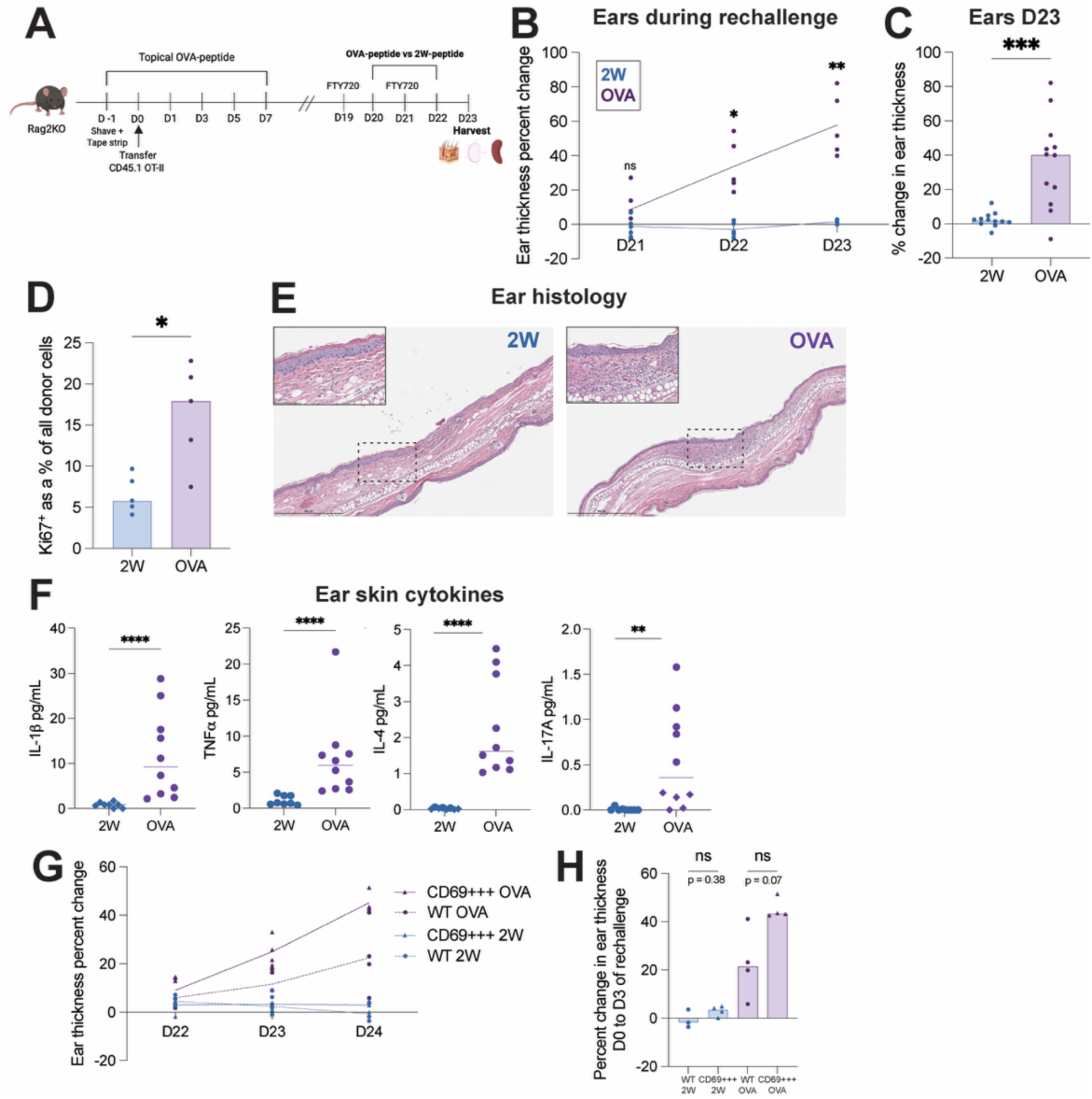
Skin-localized CD4^+^ T cells contribute to the inflammatory response following topical antigen rechallenge. (A) Schema for topical antigen rechallenge; (B) Ear thickness as a percent change from the first day of antigen rechallenge, two-way ANOVA with Šidák’s multiple comparison test; (C) Ear thickness as a percent change between first day of antigen rechallenge and harvest day, pooled across three experiments; (D) Ki67 expression as a percent of all donor cells in PMA/ionomycin ex-vivo stimulated back skin from 2W or OVA rechallenged mice at day 23; (E) Representative ear histology from 2W or OVA rechallenged mice at day 23; (F) Cytokine production as measured by whole skin ear ELISA from 2W or OVA rechallenged mice at day 23, diamonds indicate values that are near or below the limit of detection; (G) Ear thickness as a percent change from the first day of antigen rechallenge in mice either receiving WT or CD69 overexpression (CD69++) donor cells; (H) Ear thickness as a percent change between first day of antigen rechallenge and harvest day in mice either receiving WT or CD69 overexpression (CD69++) donor cells, Brown-Forsythe and Welch ANOVA with Dunnett’s T3 multiple comparison test. C is compiled from 3 independent experiments. F is compiled from 2 independent experiments. Bars indicate median. Mann-Whitney test used for unpaired analyses unless otherwise noted. * p < 0.05, ** p < 0.01 ***, p < 0.001, ns = not significant.

Next, we investigated whether CD69 expression among CD4^+^ T cells could modulate this inflammatory rechallenge response. We performed parallel transfers of WT and CD69+++ OT-II donor cells into recipient mice with initial OVA priming through day 7, followed by the same 2W versus OVA peptide rechallenge described in **Figure 5A**. When examining control 2W treated mice at day 23, recipients with CD69+++ donor cells had similar donor cell Ki67 expression but trending increases in donor cell numbers compared to recipients with WT donor cells, recapitulating results from figure 3 (**Fig. S5B, S5C, S5D, S5E**). Furthermore, the 2W treated recipients did not show ear thickness increases or differences in ear thickness based on donor cell genotype (**Fig. 5G**, **5H**). When examining OVA-challenged mice, recipients with CD69+++ OT-II donor cells showed a trend toward increased ear thickness compared with rechallenged mice that received WT OT-II donor cells (**Fig. 5G**, **5H**). This upward trend in ear thickness suggests that CD69 expression enhances the inflammatory response to topical antigen re-exposure.

## Discussion

We developed an OT-II adoptive transfer model that leverages topical peptide application, yielding a durable population of antigen-specific CD4^+^ T cells in the skin. The population of skin OT-II donor cells remains detectable 6-months after the last antigen exposure and re-expands upon topical antigen rechallenge making this a valuable tool for dissecting skin CD4^+^ T cell residency in the absence of overt, ongoing tissue inflammation. Progressively increasing CD69 levels in the skin donor population post-transfer motivated us to dissect the role of this surface receptor in CD4^+^ T cell skin accumulation. Genetic manipulations to either perturb or overexpress CD69 in our adoptive transfer model demonstrated its clear contribution in establishing an enduring CD4^+^ T cell skin population. Our mechanistic studies suggest that CD69-augmented skin CD4^+^ accumulation is likely not driven by increased proliferation or reduced apoptosis and may rather stem from a modest increase in skin dwell time as assessed by skin-restricted labeling of CD4^+^ T cells. Extending our model to a rechallenge response caused in-situ CD4^+^ expansion and skin pathology, indicating that antigen-specific skin CD4^+^ T cells play a role in orchestrating the inflammatory response to repeat topical antigen. Further magnification of tissue pathology in the setting of CD4^+^ T cell CD69 overexpression suggests that CD69 levels also modulate the extent of the rechallenge response, although we cannot disentangle here whether this stems just from their increased numbers after initial priming or additional changes in their behavior upon antigen re-encounter.

Here we provide evidence of a functional role for CD69 in both CD4^+^ T cell skin accumulation and the antigen-specific in-situ response to topical rechallenge. A novel aspect of our approach includes use of a CD69 overexpression model, specifically one that generates physiologic increases in CD69 from its endogenous locus. This approach avoids limitations associated with using only knock-out models where an absence or substantial reduction in tissue-resident cells prevents study of their ongoing behavior and traits, such as a tissue-adapted transcriptional and metabolic programs. Furthermore, because our model establishes a tractable skin CD4^+^ population in the absence of ongoing tissue inflammation, it represents an important tool to interrogate mechanisms underlying CD4^+^ T cell skin behavior under homeostatic conditions. As such, it is complementary to the infection^5^ and delayed type hypersensitivity^9^ models that have already been developed. Finally, our model relies on repeated topical antigen applications, mimicking human skin’s frequent and regular exposure to environmental antigens.

In our model, we found that effects of modifying CD69 expression are different in skin versus lymphoid organs. CD69-deficient CD4^+^ donor cells accumulated in the skin at significantly lower rates than WT donor cells, analogous to studies performed with CD69-deficient CD8^+^ T cells.^15^ CD69-deficient donor cells had a similar disadvantage in the SDLN, consistent with known mechanisms by which CD69 can promotes lymph node cell retention by binding to and internalizing S1PR1, a receptor needed for lymph node eggress.^26,27^ When co-transferring WT and CD69 overexpressing (CD69++) donor cells, we found that CD69++ donor cells had an advantage in the skin that was maintained through day 24 post-transfer. In contrast, CD69 overexpression did not significantly alter accumulation in the SDLN. This difference between tissues may relate to our observation that CD69++ donor cells have only modestly increased CD69 levels and, relative to the SDLN, the skin environment may make cells more sensitive to small changes in CD69 expression. Additionally, the minimum CD69 expression needed for SDLN retention may be lower than that needed in the skin.

Having seen the clear advantage conferred by CD69 in CD4^+^ T cell skin accumulation, we sought to further dissect the mechanistic basis for this observation. Our longitudinal skin-restricted labeling studies showed that CD69 may lead to mild increases in CD4^+^ skin dwell time. This skin-restricted labeling was performed in a polyclonal setting, and we hypothesize that CD69 expression may lead to an even greater increase in skin dwell time when studied in the context antigen-specific CD4^+^ T cells after topical antigen delivery. Ki67 expression, CTV dilution, and annexin V expression were similar between WT and CD69++ donor cells, making it less likely that CD69 modulates skin accumulation via cell proliferation or apoptosis. Intradermal transfers of CD8^+^ T cells have shown that CD69’s role in CD8^+^ T cell skin retention is dependent on S1PR1 downregulation.^33^ In our model, inhibiting S1PR1 after establishment of CD4^+^ donor cells in the skin did not mitigate the CD69++ donor cell advantage over WT. One possible explanation for this finding is that S1PR1 downregulation is dispensable for CD4^+^ skin accumulation. If CD4^+^ T cell skin accumulation is independent of S1PR1 expression, this may partially explain why skin CD4^+^ T cells traffic to SDLN more frequently than CD8^+^ T cells. A second potential model is that S1PR1 downregulation is needed for early stages of CD4^+^ skin accumulation but not for continued maintenance. A third possibility is that S1PR1 downregulation by CD69 does play a role in CD4^+^ T cell skin accumulation, but this role is redundant with other chemokines or G protein coupled receptors. We did not inhibit S1PR1 during early timepoints in the adoptive transfer model because this would inhibit donor T cells from exiting lymph nodes to initially seed peripheral tissues. We did not inhibit S1PR1 for extended periods of time after topical skin-restricted labeling because chronic FTY720 can induce apoptosis.^42^ Future studies will be needed to investigate the relationship between CD69 and other skin-associated receptors, including CXCR6. Recently, CXCR6 was mechanistically linked to a long-lived skin CD4^+^ population with pathogenic potential.^9^

While CD69 overexpression created a durable advantage for antigen-specific CD4^+^ T cells in skin, our model cannot distinguish the contribution of CD69 in skin T cell accumulation versus maintenance. Adoptive transfers with CD8^+^ T cells have shown that CD69-deficient cells are lost in the skin at a faster rate than CD103-deficient T cells, suggesting that, at least for CD8^+^ T cells, CD69 may have a larger role in initial skin establishment.^15^ Tools to allow inducible and skin-specific manipulation of CD69 will be needed to thoroughly dissect the role of CD69 in CD4^+^ T cell skin accumulation versus maintenance, and to distinguish from that of CD103. Photoactivatable Cre-loxP systems^43^ and topical delivery of 4’hydroxytamoxifen^3^ are two key technologies that enable skin-restricted genetic recombination that, when adapted for these questions, will enable better mechanistic disentanglement between accumulation and maintenance.

We further used our adoptive transfer model to study skin CD4^+^ T cell dynamics during topical antigen rechallenge. Topical rechallenge led to in-situ donor cell proliferation, elevated tissue cytokine levels, and increased ear thickness. These results were observed in the presence of the S1PR1 antagonist, FTY720, indicating that in situ proliferation of OT-II CD4^+^ T cells present in skin at the time of rechallenge contributes to the magnitude of tissue pathology. The persistence of this antigen-specific CD4^+^ donor population in the absence of ongoing antigen delivery along with its re-expansion upon repeat antigen exposure strongly suggest a memory phenotype. These findings are consistent with similar observations of in-situ proliferation and the pathogenic contributions of skin-resident antigen-specific CD4^+^ T cells in *C. albicans* infection^5^ and delayed type hypersensitivity.^9^ Together, these data support a model wherein repeat topical antigen exposure can generate a population of skin-localized CD4^+^ T cells that are poised for a magnified and site-specific antigen response.

Given that CD69 promoted enduring CD4^+^ T cell skin accumulation, we also asked whether its expression in antigen-specific donor cells impacted the rechallenge response. Indeed, CD69 overexpression led to trending increases in ear thickness upon rechallenge, thus nominating pathways downstream of CD69 as new candidates for therapeutics to address chronic skin inflammation. Future studies will be needed to fully dissect mechanisms by which CD69 expression enhances rechallenge responses, and whether it is dependent on T-cell receptor signaling. Likewise, future work will inform skin-specific cues and cell-intrinsic factors mediating CD4^+^ T cell CD69 expression and whether they overlap with IL-7, IL-23, or CXCL16 signaling – pathways that have already shown to impact skin CD4^+^ T cell survival and cytokine production.^5,9,16^ Recently, a combination of ChIPseq, RNAseq, and adoptive transfers showed that the transcription factor hepatic leukemia factor (Hlf) binds to the CD69 promoter and facilitates lung CD4^+^ T cell accumulation, especially in inflammatory contexts.^44^ It is intriguing to hypothesize that CD69 is regulated through a transcriptional network shared by CD4^+^ T cells in a variety of peripheral tissues, including both skin and lung.

Skin CD4^+^ T cells play essential roles in barrier defense and skin homeostasis while also contributing to inflammatory skin conditions. Designing effective therapeutics for chronic relapsing skin disease requires not only understanding the pathways regulating CD4^+^ T cells during inflammation but also those underlying more homeostatic states. A comparison of both states enables creation of targeted therapies that prevent or mitigate inflammation while also maintaining the homeostatic functions of CD4^+^ T cells in the skin. To achieve this, an array of complementary models to study skin CD4^+^ T cells will be required. Increasingly, the field is recognizing crucial skin homeostatic functions as well as inflammatory memory as maintained in the interaction between cell types rather than intrinsic to specific immune cells. Interrogating each CD4^+^ T cell model in terms of the skin niche it creates will provide greater insight into how CD4^+^ T cells mediate skin health and how we can restore these symbiotic interactions in disease states.

## Materials and Methods

### Experimental Animal Use

All mouse strains described below were bred and maintained in the University of California San Francisco’s (UCSF) specific pathogen-free (SPF) facility on the Parnassus campus. Wild-type C57BL/6 and B6.Cg-Rag2*^tm1.1Cgn^*/J “*Rag2^−/-^*” (Jax:008449) mice were purchased from Jackson Laboratories (Bar Harbor, ME). B6.SjL-Ptprc*^a^* Pepc*^b^*/BoyJ “CD45.1” (Jax:002014) and B6.Cg-Tg(TcraTcrb)425Cbn/J “OT-II” (Jax:004194) mice were provided by Michael Rosenblum (UCSF), B6(120X1)-Tg(Cd4-cre/ERT2)11Gnri/J “*Cd4^CreERT2^*”(Jax:022356) *B6.Cg-Gt(ROSA)26Sor^tm^*^14^*^(GAG-tdTomato)Hze^/J* “Ai14 reporter” (Jax:007914) mice by Sagar Bapat (UCSF) and *C57BL/6-Tg(UBC)30Sha/J* “uGFP” (Jax:004353) mice by Max Krummel (UCSF), B6.Cg-Ndor1*^Tg(UBC-cre/ERT2)1Ejb^*/1J “Ubiquitin^CreERT2^” mice (Jax:007001) by Jackson Laboratory, B6.129X1-*Gt(ROSA)26Sor^tm1(EYFP)Cos^*/J “Rosa26YFP” mice (Jax:006148) by Clifford Lowell, Tg(CAG-KikGR)33Hadj/J “KikGR” mice (Jax:013753) by Jason Cyster, CD69 full 3’UTR knockout by Mark Ansel, CD69 beta 3’UTR knockout by Mark Ansel. CD45.2 OT-II, CD45.1/2 and CD45.1 OT-II *Rag2^−/-^* mice were bred in the Scharschmidt lab. Littermates of the same sex were socially housed under a 12-hour light/dark cycle with ad libitum access to feed. For all experiments, adult mice were seven to twelve weeks old unless otherwise specified. Littermates or age-matched animals were used for all experiments, with mixed sexes used throughout. All animal work was performed following the <u>National Institutes of Health</u> Guide for the Care and Use of Laboratory Animals and the guidelines of the Laboratory Animal Resource Center. All animal protocols were approved by the UCSF <u>Institutional Animal Care and Use Committee</u> (Protocol # AN204200).

### Topical Ova Peptide Model of Skin-localized OT-II cells

To prepare the skin for topical OVA application, adult mice were anesthetized with isoflurane on experimental day −1, and the hair was removed from the back skin by shaving with electric clippers, followed by application of depilatory cream (Nair™ Men Hair Remover Body Cream) for one minute. Adhesive tape (Shurtape HP-500 Heavy Duty Grade Packaging Tape) was then applied and removed from the back skin three times. After tape stripping a slight sheen and mild erythema was present on the remaining layers of epidermis but there was rarely any pinpoint bleeding. A topical application of 100 uL of OVA peptide (Ana-Spec Cat. # AS-27025) in DMSO (0.125 ug/mL) was pipetted onto the back skin and evenly spread using a foam-tipped swab soaked in DMSO. Repeat applications of OVA peptide to back skin using the above protocol were then performed on days 0, 1, 3, 5 and 7. For experiments evaluating the primary response, mice were culled on day 8 for tissue collection. For rechallenge experiments, mice were culled on day 21 for tissue collection.

Adoptive Transfer: On day 0, congenically labeled OT-II cells were adoptively transferred into recipient mice one day after the tape-stripping and Ova peptide treatment described above. OT-II cells from the lymph nodes and spleens of adult mice were harvested and mechanically dissociated into enriched RPMI using a 40 uM filter. Single-cell suspensions isolated from the spleen were ACK lysed for 10 minutes to remove red blood cells. OT-II cells were then isolated using the EasySep™ Mouse CD4^+^ T Cell Isolation Kit (Catalog No. 19852) according to the manufacturer’s instructions. Isolation kit efficiency was previously validated via flow cytometry. After isolation, 500,000 – 1,000,000 OT-II cells in 50 uL were adoptively transferred to recipient mice via retro-orbital injection.

### Rechallenge

Peptide was delivered in a solvent with a 4:1 ratio of acetone: DMSO. Mice received 10 ug FTY720 per gram of body weight in 0.9% sodium chloride intraperitoneally on day 19 and day 21 post-adoptive transfer. Mice received 100 uL of 0.125 mg/mL topical OVA peptide or 2W peptide on day 20, 21, and day 22 post-adoptive transfer. Mice were sacrificed on day 23.

### IV Labelling

For IV labelling, mice received a retroorbital injection of 3 ug of CD45.1 PE in 100 uL of sterile PBS. After 2 minutes and 45 seconds, mice were euthanized using CO_2_. After death, the abdominal aorta was immediately cut to allow the blood to drain. Using a 21-gauge needle, 5 mL of PBS was then injected into the left ventricle to perfuse the lungs. Tissues were then quickly harvested, starting with the lungs and mediastinal lymph nodes.

### Tissue Processing

Spleen: Spleens were harvested and then mechanically disaggregated into 2 mL of enriched RMPI media using a 40 uM filter into 2 mL of enriched RPMI media (RPMI 1640 media with 2 mM L-glutamine, 1 mM sodium pyruvate and nonessential amino acids, 55 μM β-mercaptoethanol, 20 mM HEPES, 100 U/ml penicillin, 100 μg/ml streptomycin, 10% calf serum) with an additional 3 mL of media used to rinse the filter, dish and syringe. After centrifugation at 1500 RPM for 5 minutes, red blood cell lysis was performed by incubating splenic single-cell suspensions in 1 mL of ACK Lysis buffer for 8 minutes at RT.

#### Lymph nodes

Lymph nodes, including skin-draining or mesenteric as specified, were harvested and chopped in 200 uL of HBSS media (HBSS, 10mM HEPES, 10% calf serum) in a 12-well plate. For enzymatic digest, 1.5 mL of lymph node digest solution was added to each well (HBSS Media, Collagenase D 2.887mg/mL (Sigma, #11088866001), DNAse 1 0.231 mg/mL). Lymph nodes were incubated with digestion solution for 30 minutes at 37°C, mixed via pipetting with a P1000, then incubated for another 30 minutes at 37°C. To stop enzymatic digestion, 50 uL of 0.5M EDTA was added to each well and the plate was incubated for another 5 minutes at 37°C. Digested lymph nodes were then passed through a 40 uM filter and rinsed with 2 mL of HBSS media prior to staining with antibodies.

#### Back Skin

The entire back skin was harvested, the subcutaneous fat was removed by gentle scraping and the tissue minced with scissors in 1 mL of skin digest solution (RPMI 1640 media with 2 mM L-glutamine, 1 mM sodium pyruvate and nonessential amino acids, 55 μM β-mercaptoethanol, 20 mM HEPES, 100 U/ml penicillin, 100 μg/ml streptomycin, 4 mg/mL Collagenase XI, 0.1 mg/mL DNAse 1). After mincing, an additional 2 mL of skin digest solution was added to bring the total digest volume to 3 mL per 0.3 – 0.5 grams of back skin. Back skin in skin digest media was then incubated for one hour at 37°C, vortexed and incubated for another 45 minutes to one hour. The digest was then quenched with 5 mL of enriched RPMI media and skin cell suspensions were passed through a sterile 40 uM filter and washed with enriched RPMI media before antibody staining.

#### Ears Skin

Ears were removed and forceps used to split the anterior and posterior sides from each other. The entire tissue was then minced with scissors in 500 uL of skin digest, with an additional 1.5 mL of digest added prior to incubation. Ears were then incubated for 45 minutes at 37°C, vortexed and incubated for another 45 minutes at 37°C. The digest was quenched with 2 mL of enriched RPMI media, and the ear cell suspensions were then passed through a 40 uM filter and washed with enriched RPMI media before antibody staining.

#### Lungs

Lungs were first mechanically disaggregated in 5 mL of lung digest (HBSS, Liberase TM 0.2 mg/mL, 0.04 mg/mL) using a Miltenyi gentleMACS® Dissociator. Lung suspensions were then incubated for 35 minutes at 37 °C with shaking at 200 RPM. Lung suspensions were then passed through a 40 uM filter, washed with 5 mL of enriched RPMI, and spun at 1500 RPM for 5 minutes. Cell pellets were resuspended in 1 mL of ACK Lysis buffer for 1.25 minutes at RT then washed in 5 mL of enriched RPMI prior to antibody staining.

### Flow Cytometry

#### Cell Counting

Single cell suspensions from tissues were resuspended in 1 ml of PBS with 25 uL of the cell suspension then combined with 25 uL of CountBright™ Plus Absolute Counting Beads (Invitrogen # C36995) to calculate absolute cell numbers.

#### Conventional Flow

Single cell suspensions were incubated with a viability marker (Tonbo Catalog No. 13-0865-T100/13-0870-T100) in PBS for 15 minutes at room temperature. Surface stain prepared in blocking solution (PBS, 4% Rat Serum, Fc block) was then added for an additional 30-minute incubation at 4°C. For intracellular staining, cells were fixed and permeabilized with the Foxp3 staining kit (eBioscience, Catalog No. 00-5523-00) per kit instructions then incubated in the Foxp3 permeabilization buffer with intracellular staining antibodies for 60 minutes at 4°C. Cell events were measured on a BD LSRFortessa™ (BD Biosciences).

#### Spectral

Viability and surface staining were performed as described above for conventional flow cytometry. Cells were then fixed in 2% formalin for 45 minutes at 4°C and washed with Foxp3 permeabilization buffer + 2% rat serum. Intracellular staining was then performed by first incubating cells with anti-TCRgd in Foxp3 permeabilization buffer + 2% rat serum for 20 minutes at 4°C then adding additional antibodies for an overnight incubation at 4°C. Cell events were measured on a Cytek® Aurora (Cytekbio).

#### Annexin V staining

Annexin V staining was performed using an Annexin V Detection Kit (eBioscience, 8800-8007-72). For Annexin V ex-vivo SDLN single cell suspensions were stained after four days of culture with OVA peptide. Cells were in a 96 well V bottom plate at 5e6 cells/mL, resuspended in 100 uL of 1X binding buffer followed by 5 uL of Annexin V conjugated to APC. Cells were incubated for 10-15 min in room temperature before washed with binding buffer and incubated with extracellular staining cocktail. A fluorescence minus one control was used to gate Annexin V positive cells. Cells treated with 5 uM staurosporine were used as an apoptosis positive control. Cell fluorescence was assessed using spectral flow.

#### CTV staining

Cell trace violet dilutions were performed by incubating CD4+ enriched SDLN cells in 2 mL of pre-warmed PBS and 1 uL of cell trace violet (Thermo Fisher C34557) for 10min in a 37°C water bath before quenching stain with 10mL of pre-warmed media. Cell fluorescence was assessed using conventional flow.

#### S1PR1 staining

S1PR1 staining was performed at 4°C with a FACS staining buffer (FSB) containing 0.05% sodium azide, 1mM EDTA, and 0.5% calf serum pH 7-7.5. Primary antibody was anti-mEDG-1/S1P1 monoclonal 1gG2a clone 713412 (RnD Systems MAB7089). Cells plated in a 96 well V bottom plate were incubated in 25 uL of 75 ug/mL primary antibody in FSB with 2% normal mouse serum for 90 minutes at 4°C. Cells were incubated in 25 uL of 1:100 secondary antibody (donkey anti-rat IgG-Biotin Jackson Immuno Research 712066153) in FSB with 2% normal mouse serum for 40min at 4°C. Cells were incubated in 25uL of tertiary antibody (streptavidin-APC Biolegend 405207) in FSB with 2% normal mouse serum and 2% normal rat serum for 30min at 4°C. Cells were washed twice with cold FSB between each incubation step. A fluorescence minus one control was used to gate S1PR1 positive cells. Cell fluorescence was assessed using spectral flow.

### Imaging

#### Skin Processing

In imaging experiments, the topical Ova peptide model protocol was followed with a few alterations to enable imaging of adoptively transferred and endogenous CD4^+^ T cells in the back skin. On day 0, 2×10^6^ GFP^+^ OT-II cells from uGFP OT-II mice were adoptively transferred via retroorbital injection to CD4-CreERT2xAi14 recipient mice. Before topical Ova application on days 1, 3, 5 and 7, the active metabolite of tamoxifen, 4’hydroxytamoxifen, was applied to the shaved and depilated back skin (100 uL of 100 μg/ml 4’OHT in acetone). On day 8, back skin was harvested and the subcutaneous fat removed. The back skin was floated dermis side down in 2% PFA for 1 hour at 4°C, then submerged in the 2% PFA for an additional 2 hours at 4°C. After initial fixation, back skin was submerged in 30% sucrose at 4°C overnight then cut into 1×1 cm squares and embedded in O.C.T., flash frozen, and stored at −80°C until further processing.

#### Tissue Antibody Staining

Thick 200 μm sections were sliced from O.C.T embedded skin blocks using a cryostat. Sections were washed 3 times in PBS, then incubated in blocking solution (PBS, 0.3% TritonX-100, 1% secondary-host serum, 1% BSA) for 24 hours at 37°C. Sections were then incubated with primary antibodies in blocking solution for 48 hours at 37°C, washed overnight at 37°C in Ce3D wash buffer (PBS, 0.3% TritonX-100, 0.5% 1-thioglycerol), then incubated with secondary antibodies diluted in blocking solution for 72 hours at 37°C. For tissue clearing, secondary antibodies were removed with a 6-hour wash at 37°C in Ce3D wash buffer then cleared with Ce3D clearing solution (40% n-methylacetamide) for 12 – 24 hours before imaging.

#### Confocal Microscopy

Back skin section images were acquired on a Leica SP8 Upright laser-scanning confocal microscope featuring a 405 nm laser and a tunable white-light laser (470 nm–670 nm). Two full skin section scans were generated per mouse with a z-step size of 8 μm using the 20× water-immersion objective. The individual z-stacks were compiled to 3D using the Leica Application Suite X (Leica microsystems) with individual OT-II and endogenous CD4^+^ T cells annotated using Imaris software (v10.2, Andor Technology PLC).

### CRISPR editing of primary murine CD4^+^ T cells

A 24-well flat-bottom culture plate was coated for 4h at 37°C with 5 μg/mL NeutrAvidin in PBS. Murine skin-draining lymph nodes were dissected, and CD4^+^ T cells were enriched by negative selection using STEMCELL Technologies EasySep™ kit (#19852). Cells were then resuspended at 1e6 cells/mL in complete Kool Aid media containing 0.25 μg/mL CD3e-biotin, 1 μg/mL CD28-biotin, 50 IU/mL hIL-2, 2.5 ng/mL hIL-7, and 50 ng/mL hIL-15. Complete Kool Aid media consisted of 4.5 g/L glucose, 0.584 g/L L-glutamine, 3.7 g/L NaHCO3, non-essential amino acids, MEM essential vitamins, 0.116 g/L L-arginine HCl, 0.036 g/L L-asparagine, 0.006 g/L folic acid, penicillin-streptomycin, 2 mM GlutaMax, 10 mM HEPES, 1 mM sodium pyruvate, 10% fetal calf serum, and 100 μM β-mercaptoethanol. Cells were seeded in the NeutrAvidin -coated plate at 1e6 cells per well in a volume of 1 mL and cultured at 37C in 5% CO_2_. After 48h of anti-CD3/CD28-mediated activation, cells were electroporated in Lonza Buffer P3 (Lonza V4XP-3012) with final concentrations of 4.255 μM tracrRNA (Integrated DNA Technologies #1072532), 4.255 μM crRNA (ssRNA targeting locus of interest) (Integrated DNA Technologies), 4.255 μM electroporation enhancer (Integrated DNA Technologies #1075915), and 2.13 μM Cas9-NLS protein (QB3 Macro Lab, UC Berkeley). Nuclei acids stock solutions were prepared in IDTE buffer (Integrated DNA Technologies #11010202). The non-targeting and CD69-targeting crRNAs were obtained from Integrated DNA Technologies (#1072544 and #507484207, respectively). The nucleofector was programmed with code CM-137 and each electroporation well contained 1e6 CD4^+^ enriched T cells in a total volume of 23.5 μL. After electroporation, cells were seeded in 96-well U-bottom plates at approximately 1e6 cells per well in complete Kool Aid medium containing 50 IU/mL hIL-2, 2.5 ng/mL hIL-7, and 50 ng/mL hIL-15. A 50% medium exchange was performed 48 h after electroporation. Cells were split 1:2 every other day, starting three days after electroporation. Six days after electroporation, cells were counted, resuspended at 20,000 cells/μL in sterile PBS, and transferred retroperitoneally into recipient mice, 50 μL or 1e6 cells per recipient. SDLN-derived CD4⁺-enriched T cells electroporated with a non-targeting crRNA served as negative controls.

### Photoconversion

Light source for photoconversion was a Prizmatix 415nm Silver-LED with a 1500um core diameter and numerical aperture of 0.63. Mice were anesthetized and back skin was shaved prior to photoconversion. A 2 cm diameter stencil was placed on the caudal mouse back skin and the light source was held 1 cm from the skin for 5min at a power of 10 to achieve photoconversion. The procedure was then repeated on a second 2 cm diameter region of the mid back. Mice were kept on a heating pad during the entire photoconversion procedure.

### 4’hydroxytamoxifen skin-restricted labeling

Mice were back skin was shaved and 100 ul of 100 ug/mL 4’hydroxytamoxifen in acetone was pipetted dropwise evenly across the shaved back. This topical application of 4’hydroxytamoxifen was repeated 4 times, for a total of 5 consecutive days. Positive control mice received 2-3 intraperitoneal injections of 100 mg/kg tamoxifen in corn oil. Negative control mice received topical applications of 100 uL of acetone.

### FTY720 treatment for inhibition of S1PR1

Recipient mice received 10 ug FTY720 (Selleck Chemicals S5002) per gram of body weight in 0.9% sodium chloride intraperitoneally on days 9, 11, and 13 post-adoptive transfer. Mice received 100 uL of 75 ug/mL FTY720 phosphate (Caymen Chemicals 10008639) in DMSO topically on days 10 and 12 post-adoptive transfer. FTY720 phosphate in DMSO was applied with a pipette and spread evenly over entire shaved back using a sterile foam swab soaked in DMSO.

### Luminex Cytokine Quantification

The ears of mice rechallenged with either 2w or Ova peptide were flash frozen and stored in liquid nitrogen. For protein extraction, both ears from a mouse were weighed then transferred to a cold gentleMACS M tube with cold modified RIPA buffer added at a ratio of 1 mL per 20 mg of tissue. Additionally, one Pierce Protease Inhibitor mini tablet (Thermo Fisher Scientific) was added per 10 mL of modified RIPA buffer used. Ear tissue was then homogenized via a Miltenyi gentleMACS® Dissociator using the standardized gentleMACS Protein_01 protocol twice. Tissue homogenates were then spun down for 5 min, 1500 RPM at 4°C to pellet debris. Supernatants were transferred to a clean 2 mL Eppendorf tube and spun at 15,000 g for 15 min at 4°C after which the supernatant was collected and frozen at −80°C. Protein concentrations were determined using a Pierce BSA Protein Assay Kit (Thermo Fisher Scientific). Cytokine protein concentrations were determined using a Luminex Assay Mouse High Sensitivity T-Cell 18-Plex Discovery Assay ® performed by Eve Technologies (Calgary, Canada).

### Histology

Histology was scored by a blinded practicing dermatologist. Each ear receiving scoring from at least two separate ear sections. There were four components to the ear histology scoring: epidermal thickening: absence (0) or presence (1); hypervascularization: absence (0) or presence (1); immune cell infiltrate in dermis: minimal (0), mild to moderate (1), or significant (2); and parakeratosis: minimal (0) mild to moderate (1), or significant (1). Scoring was first standardized by examining both a lowly inflamed ear and a highly inflamed ear to benchmark extremes.

## Acknowledgements

We thank Wandi Zhu and Zhongmei Li for generating and characterizing the CD69-overexpressing mice, and Rubi Catalan for maintaining the colony. We thank Sofia Caryotakis and Joanna Balcerek for advice on fluorescence microscopy, including tissue preparation and image processing, and Sofia Caryotakis and Elina Wells for advice on intravascular labeling and lung tissue processing. We thank Jarish Cohen for developing the 4-hydroxytamoxifen approach for skin-specific genetic recombination and advising on its use, and Gayatri Kolluri for guidance on 4-hydroxytamoxifen labeling. We thank Tori Yamamoto and Rosmely Hernandez for advice on CRISPR editing of primary murine T cells and for optimizing the editing protocols. We thank Susan Schwab, Victoria Hallisey, and Jason Cyster for advice on S1PR1 staining and S1PR1-mediated lymphocyte trafficking.

