## Supplemental Figures for "The surface receptor CD69 facilitates enduring CD4^+^ T cell skin accumulation"

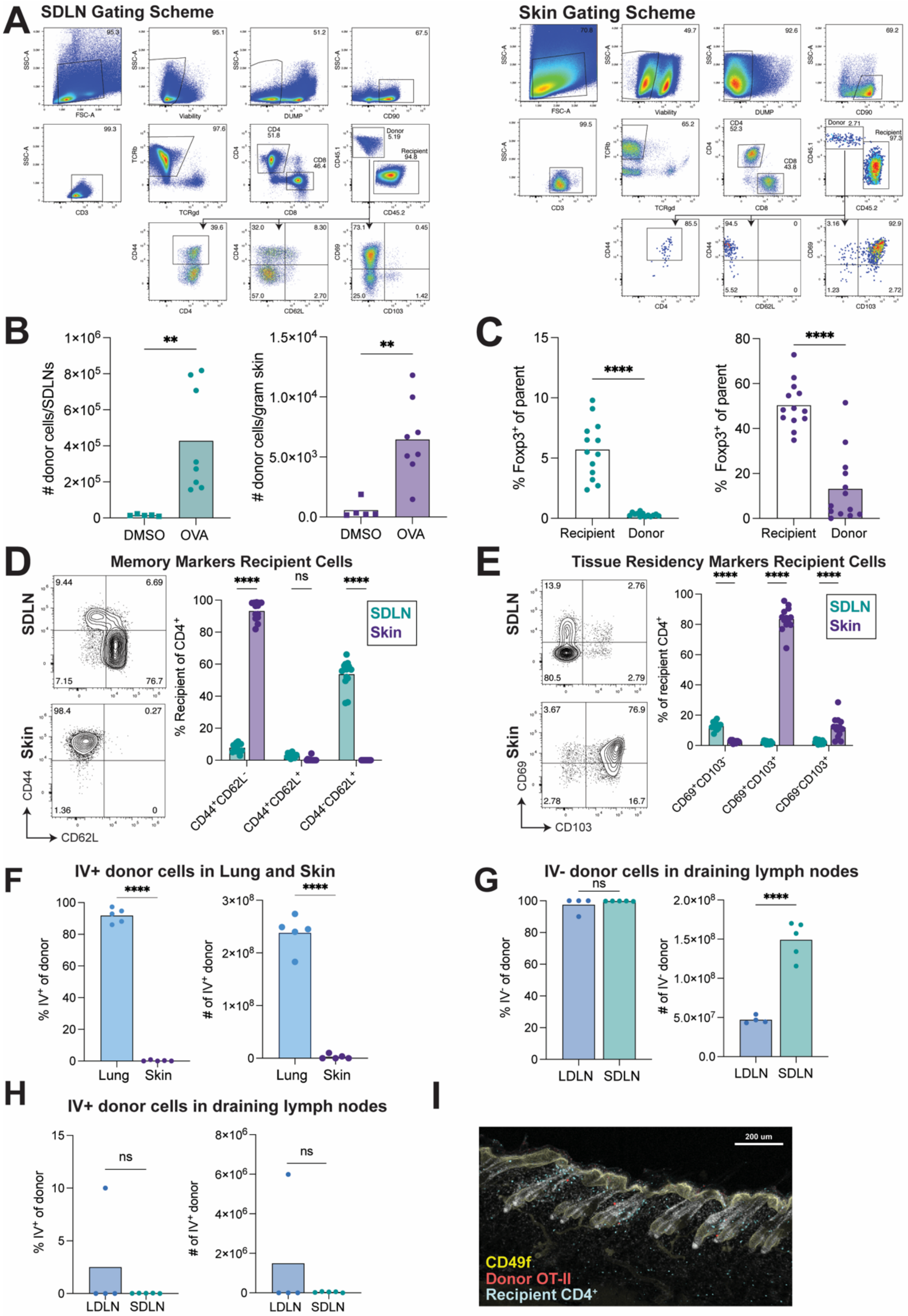


**Supplemental Figure 1.** (A) Flow cytometry gating strategies to identify donor $CD4^+$ T cell populations in the SDLN and skin; (B) Mean number of OT-II donor cells from the SDLN or skin at day 8 following topical DMSO or OVA application; (C) Mean percentages of $Foxp3^+$ Tregs in the SDLN and Skin; (D) Representative flow plots and mean percentage of recipient $CD4^+$ T cells expressing CD44 and CD62L in the SDLN and skin at day 8; (E) Representative flow plots and mean percentage of recipient $CD4^+$ T cells expressing CD69 and CD103 in the SDLN and skin at day 8; (F) Mean percentage and number of intravenous labeling-positive ($IV^+$) donor cells in the lung and skin at day 8; (G) Mean percentage and number of intravenous labeling-negative ($IV^-$) donor cells in the lung-draining lymph node (LDLN) and skin-draining lymph node (SDLN) at day 8; (H) Mean percentage and number of intravenous labeling-positive ($IV^+$) donor cells in the lung-draining lymph node (LDLN) and skin-draining lymph node (SDLN) at day 8; (I) Representative confocal image of full day 9 back skin section taken at 20x magnification Data in S1B; D-E are pooled from two independent experiments. Bars indicate mean. Statistical significance was assessed using the Mann–Whitney test for comparisons between two groups and two-way ANOVA with Bonferroni’s multiple-comparisons test when multiple comparisons were performed. *$p < 0.05$, **$p < 0.01$, ***$p < 0.001$, ****$p < 0.0001$; ns, not significant. (F) Representative confocal image of full day 9 back skin section taken at 20x magnification

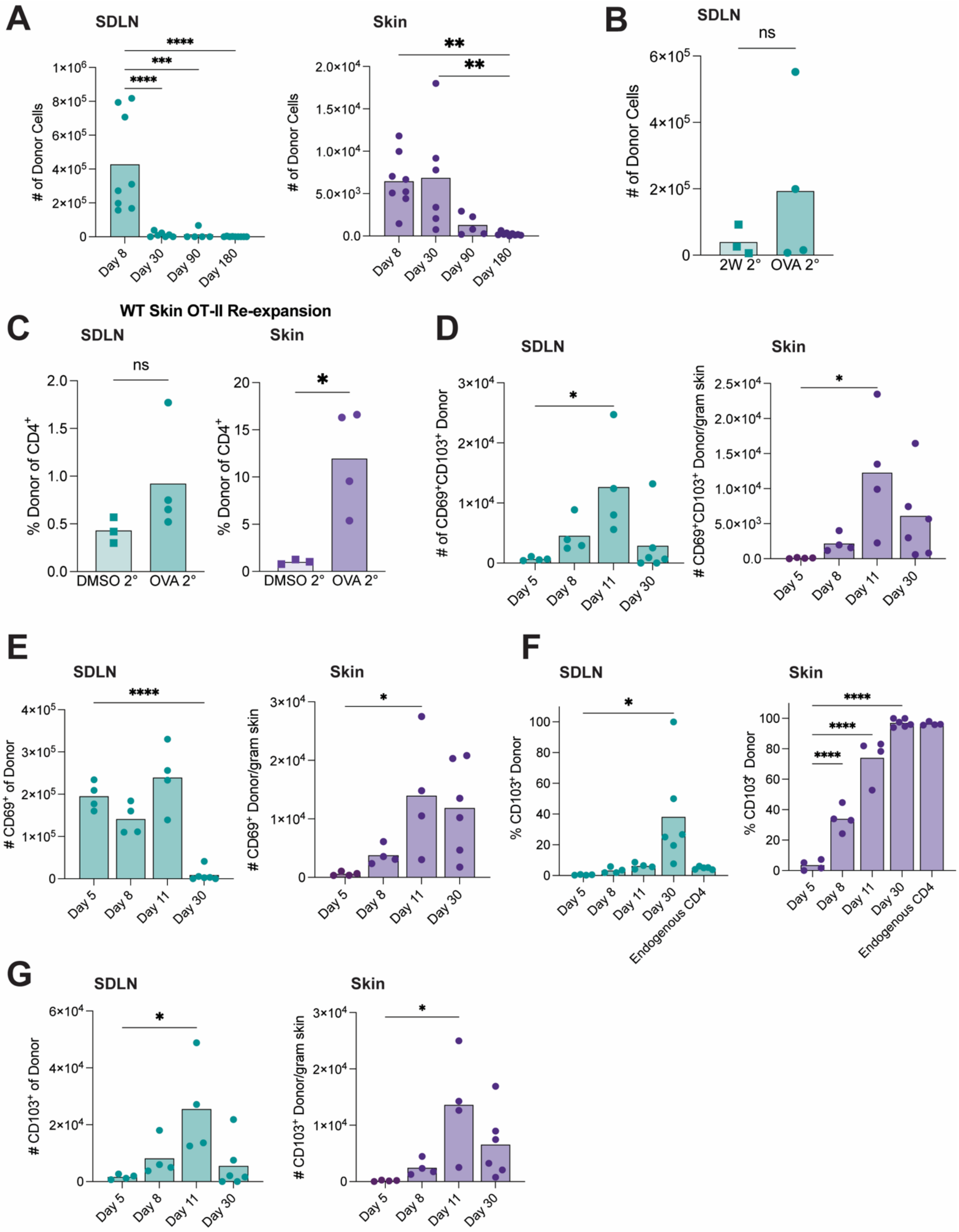


**Supplemental Figure 2.** (A) Mean number of OT-II donor cells from the SDLN or skin up to 6 months after the last antigen exposure; (B) Mean number of OT-II donor cells from the SDLN of WT mice treated with intraperitoneal FTY720 during an OVA or DMSO vehicle control rechallenge; (C) Mean percentage of OT-II donor cells from the SDLN or skin of WT mice treated with intraperitoneal FTY720 during an OVA or DMSO vehicle control rechallenge; (D) Mean number of $CD69^{+}CD103^{+}$ OT-II donor cells in the SDLN or skin during the priming period and one month after the last antigen exposure; (E) Mean number of $CD69^{+}$ OT-II donor cells, including $CD69^{+}CD103^{+}$ populations, during priming and one month after the last antigen exposure. (F) Mean percentage of $CD103^{+}$ OT-II donor cells, including those that are $CD69^{+}$ positive, in the SDLN and skin during priming and one month after the last antigen exposure; (F) Mean number of $CD103^{+}$ OT-II donor cells, including $CD69^{+}CD103^{+}$ populations, during priming and one month after the last antigen exposure. Data in S2A are pooled from three independent experiments and data in S2D – G are pooled from two independent experiments. Bars indicate mean. Statistical significance was assessed using the Mann–Whitney test for comparisons between two groups and two-way ANOVA with Bonferroni’s multiple-comparisons test when multiple comparisons were performed. *$p < 0.05$, **$p < 0.01$, ***$p < 0.001$, ****$p < 0.0001$; ns, not significant.

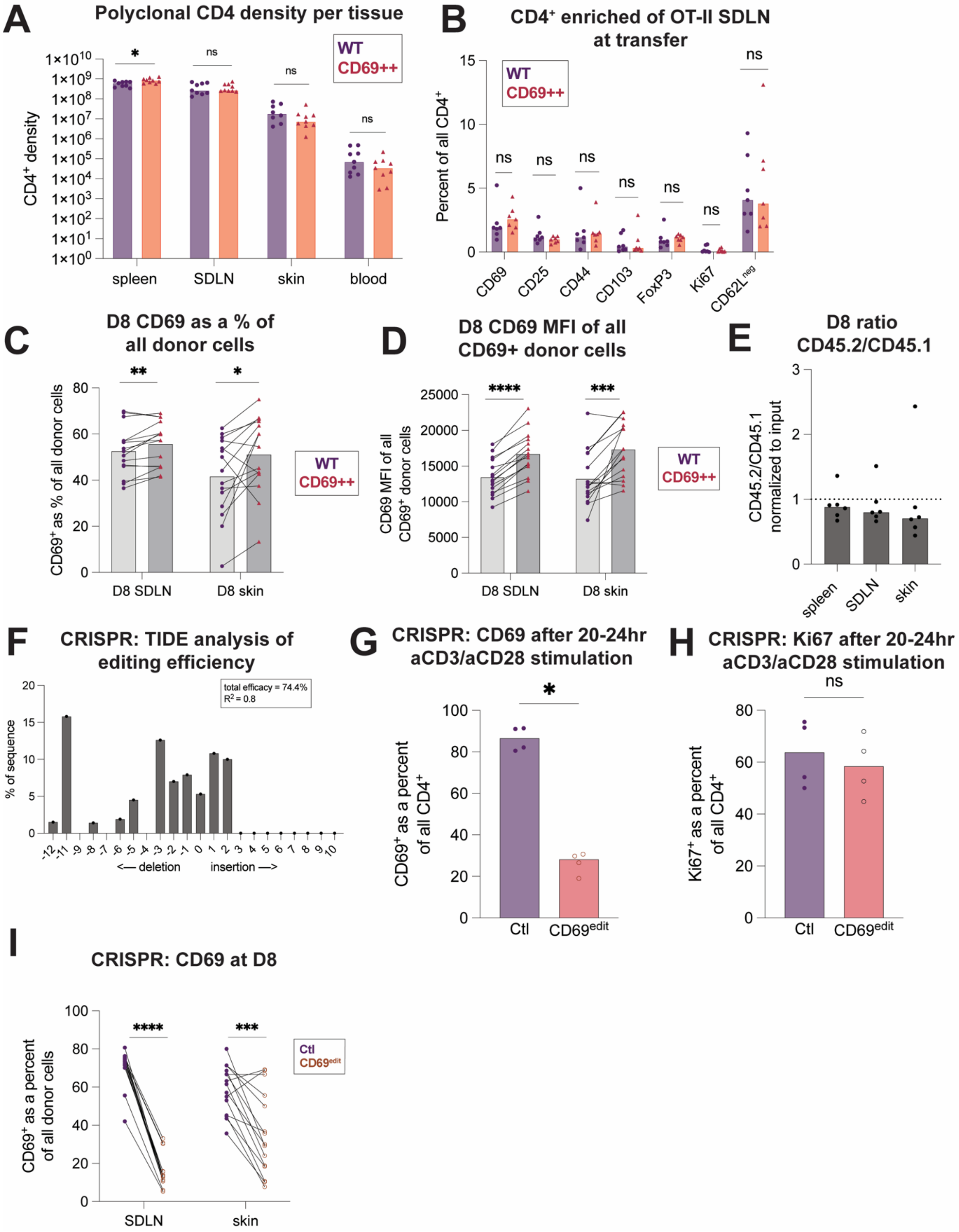


**Supplemental Figure 3.** (A) $CD4^+$ density in the spleen, SDLN, and skin in WT and CD69++ polyclonal mice, two experiments; (B) Phenotype of CD4+ enriched WT and CD69++ OT-II SDLN cells at the time of adoptive transfer, 7 experiments; (C) CD69 positive as a percent of all donor cells in the SDLN and skin at day 8 post-transfer, 4 experiments; (D) CD69 MFI of all CD69 positive donor cells in the SDLN and skin at day 8, 4 experiments; (E) Ratio of CD45.2 WT OT-II to CD45.1 WT OT-II donor cells at day 8 in the spleen, SDLN, and skin, normalized to the cell ratio at transfer, 4 experiments; (F) TIDE analysis of CRISPR editing efficiency at the CD69 locus; (G) CD69 expression in non-targeting control and CRISPR edited cells after 20-24 hours of $\alpha$CD3/$\alpha$CD28 stimulation, 2 experiments; (H) Ki67 expression in aCD3/aCD28 stimulated non-targeting control and CD69 edited cells, 2 experiments; (I) CD69 expression in non-targeting control and CRISPR edited cells in recipient SDLN and skin at day 8, 2 experiments. Bars indicate median. Mann-Whitney test used for unpaired analyses. Wilcoxon matched-pairs signed rank test used for paired donor cell analyses. * $p < 0.05$, ** $p < 0.01$ ***, $p < 0.001$, ns = not significant.

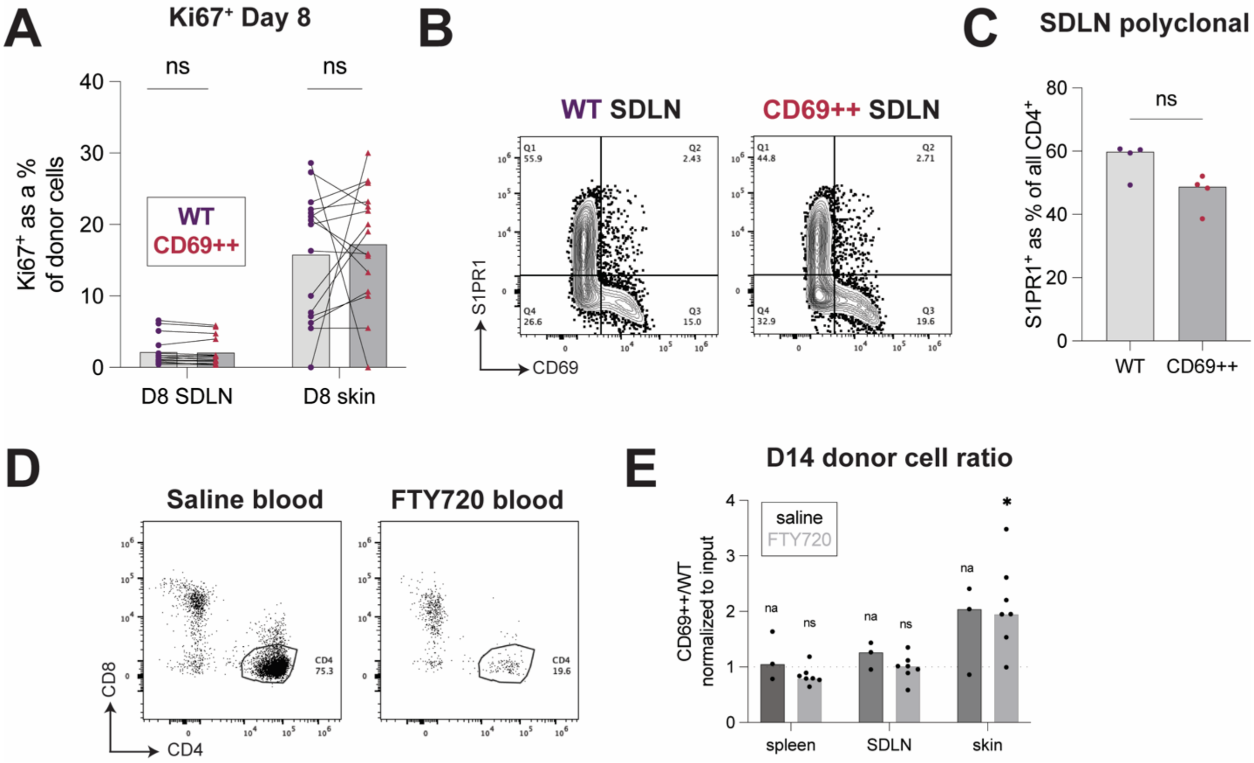


**Supplemental Figure 4.** (A) Ki67 expression as a percent of all donor cells in the SDLN and skin at day 8 post-transfer, 4 experiments; (B) Representative flow plots for S1PR1 staining of CD4+ T cells in the SDLN of WT and CD69++ polyclonal mice; (C) Quantification of S1PR1+ as a percent of all CD4+ T cells in the SDLN of WT and CD69++ polyclonal mice; (D) Representative flow plots gated on TCR$\beta$ T cells from saline and FTY720 treated mice; (E) Ratio of CD69++ to WT donor cells at day 14 from the spleen, SDLN, and skin of saline and FTY720 treated mice, normalized to the cell ratio at input, 2 experiments. Bars indicate median. Mann-Whitney test used for unpaired analyses. Wilcoxon matched-pairs signed rank test used for paired donor cell analyses. Wilcoxon signed rank test used to compare ratios to a theoretical median of 1. * $p < 0.05$, ** $p < 0.01$ ***, $p < 0.001$, ns = not significant.

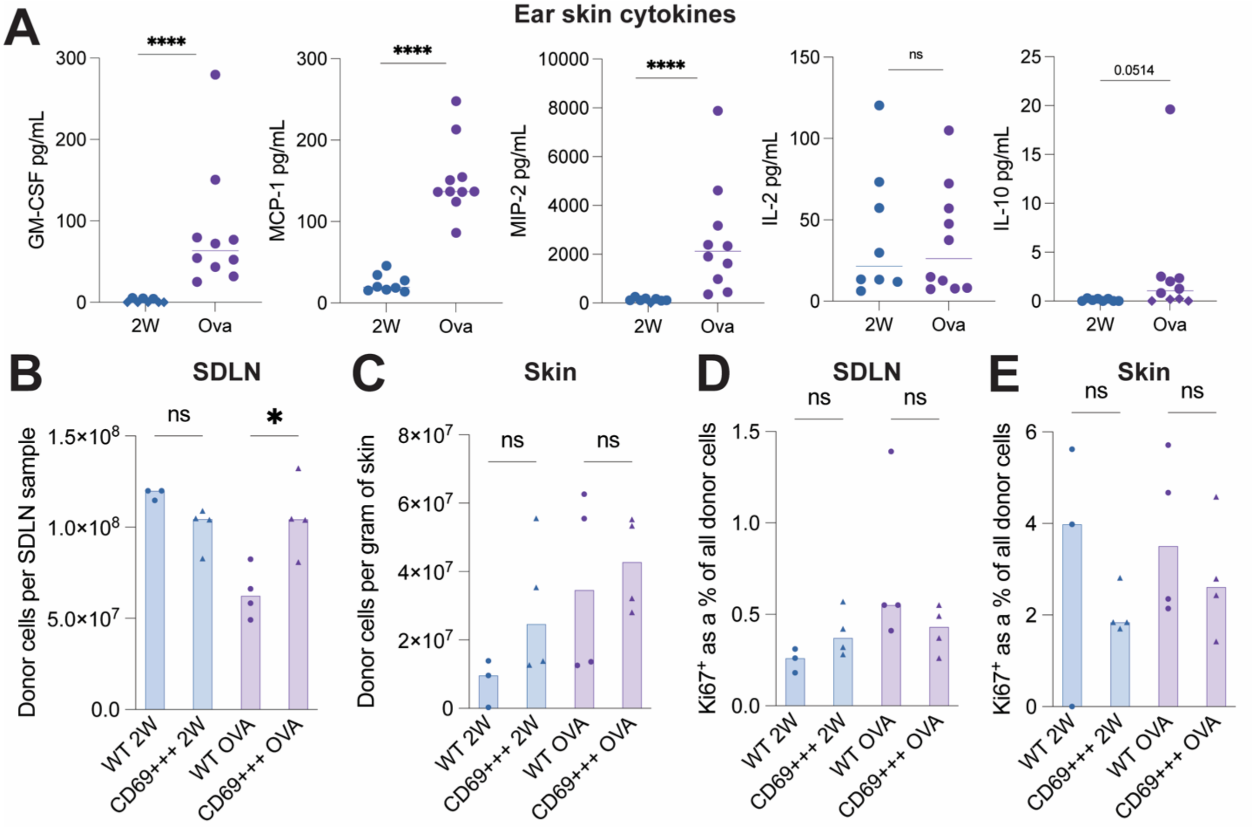


**Supplemental Figure 5.** (A) Normalized cytokine production as measured by whole skin ELISA from 2W or OVA rechallenged mice at day 23, 2 experiments, diamonds indicate values that are near or below the limit of detection; (B) WT or CD69++ donor cell absolute numbers in the SDLN of recipient mice at day 23; (C) WT or CD69++ donor cell absolute numbers in the skin of recipient mice at day 23; (D) Percent of Ki67 expression by WT or CD69++ donor cells in the SDLN of recipient mice at day 23; (E) Percent of Ki67 expression by WT or CD69++ donor cells in the skin of recipient mice at day 23. Bars indicate median. A and B used Mann-Whitney test. C-F used Brown-Forsythe and Welch ANOVA with Dunnett’s T3 multiple comparison test. * $p < 0.05$, ** $p < 0.01$ ***, $p < 0.001$, ns = not significant.
